# Striatal Morpho-Electric Diversity Transcends Dopamine D1/D2 Receptor Identity

**DOI:** 10.64898/2026.12.07.772122

**Authors:** Xin Xu, Qisheng Wang, Jun Li, Changqun Yao, Lingyong Li

## Abstract

Medium spiny neurons (MSNs) in the striatum are classically divided into dopamine D1- and D2-receptor-expressing populations with distinct electrophysiological and morphological properties associated predominantly with the direct and indirect pathways, but the cellular and circuit-level organizational principes remain incompletely understood. Using multimodal Patch-seq, we unexpectedly found that D1- and D2-MSNs exhibit broadly overlapping intrinsic morpho-electric properties. Unsupervised clustering and supervised machine learning identified and confirmed distinct neuronal phenotypes in the mouse nucleus accumbens, yet D1- and D2-MSNs showed remarkably similar distributions across these phenotypes. Analyses of independent macaque datasets further revealed that this lack of morpho-electric segregation is conserved across species and across dorsal and ventral striatal regions. These findings reveal a conserved principle of striatal cellular organization in which intrinsic neuronal phenotype is not rigidly specified by dopamine receptor identity, providing a foundation for reexamining the relationship between molecular identity, neuronal phenotype, and circuit organization in striatal computation.

## INTRODUCTION

The striatum, comprising the dorsal striatum and the ventral striatum, including the nucleus accumbens (NAc), is a central hub of the basal ganglia that integrates cortical and thalamic inputs with dopaminergic signals to regulate a broad range of behaviors^1–9^. More than 90% of striatal neurons are GABAergic medium spiny neurons (MSNs), with the remainder comprising diverse populations of interneurons^10,11^. MSNs have traditionally been classified into dopamine D1 receptor-expressing (D1-MSNs) and D2 receptor-expressing (D2-MSNs) populations, which are thought to exhibit distinct electrophysiological and morphological properties and exert opposing influences on behavior^12,13^. In the canonical model, D1-MSNs predominantly form the direct pathway, which facilitates movement and promotes reward-related behaviors, whereas D2-MSNs predominantly form the indirect pathway, which suppresses movement and promotes aversion or negative reinforcement^5,13–19^. However, accumulating evidence challenges this binary framework. D1- and D2-MSNs can be coactivated during movement rather than exhibiting strictly antagonistic activity^20–27^. Moreover, D1-MSNs contribute to the classical indirect pathway and can respond to aversive stimuli^28–30^, while D2-MSN activation can also promote reinforcement^31–33^. Together, these findings challenge the notion that dopamine receptor identity maps onto two functionally opposing MSN populations and highlight the need to reassess the cellular and circuit-level organizational principles by which MSNs orchestrate complex striatal functions.

A further question is whether the cellular principles governing striatal organization and function are conserved across striatal regions and species. Much of our current understanding of D1- and D2-MSNs derives from studies of the dorsal striatum, where these populations have been associated with distinct electrophysiological and morphological properties and preferential projections through the direct (D1-MSNs) and indirect (D2-MSNs) pathways, which have traditionally been linked to action facilitation and suppression, respectively^13,16,27,34^. These principles have often been extrapolated to the NAc, despite its distinct anatomical organization and functional roles^11,35,36^. Indeed, the striatum exhibits substantial anatomical and functional heterogeneity, with dorsal and ventral regions contributing to partially distinct behavioral processes^37–39^. Furthermore, although rodent models have been instrumental in defining striatal cellular and circuit organization^11,40^, the extent to which these principles are conserved in primates remains incompletely understood. Establishing whether morpho-electric properties and projection patterns consistently distinguish D1- and D2-MSNs across striatal regions and species is therefore essential for determining the generality of this canonical classification and identifying the cellular principles that are conserved across evolution.

Here, we used multimodal Patch-seq^41–43^, integrating electrophysiology, neuronal morphology, and single-cell transcriptomics, to systematically characterize MSN types in the mouse NAc and assess the generalizability of our findings using independent Patch-seq datasets from macaque dorsal striatum and NAc^44^. We found that D1- and D2-MSNs exhibit extensive overlap in their morpho-electric properties, a pattern conserved across rodent and primate species and across dorsal and ventral striatal regions. These findings challenge the prevailing view that dopamine receptor identity defines distinct MSN phenotypes and provide a foundation for reexamining the relationship between molecular identity, neuronal phenotype, and circuit organization in striatal computation.

## RESULTS

### Patch-Seq of Mouse NAc

To comprehensively characterize MSNs in the NAc, we performed Patch-seq on neurons sampled from wild-type C57BL/6J mice and from Cre driver lines targeting D1- and D2-MSN populations. Acute brain slices containing NAc neurons were patch-clamped and subjected to brief current injections to record electrophysiological properties at room temperature. Following electrophysiological recording, cells were filled with biocytin for subsequent morphological reconstruction. RNA was extracted and sequenced using the Smart-seq v4 protocol^45^ (Figure S1A). In total, we obtained whole-cell recordings from 1,349 neurons derived from 286 WT, 138 Drd1-Cre/Ai14, and 217 A2a-Cre/Ai14 mice. mRNA from 643 neurons passed initial sequencing quality control. Neurons with low read counts or evidence of RNA contamination were excluded, yielding a final dataset of 622 neurons with an average of 0.62 million exonic and 0.26 million intronic reads (mean ± s.d. of log10-transformed counts: 5.765 ± 0.406 and 5.403 ± 0.378). On average, 9,606 ± 1,453 genes were detected per cell and included in downstream analyses (Figure S1B-J). Morphological reconstructions were performed for 187 neurons with sufficient biocytin staining.

Single-cell RNA sequencing of dissociated NAc cells has classified D1- and D2-type MSNs into eight distinct subtypes, each characterized by unique marker gene expression profiles and anatomical distributions^46^. To place our Patch-seq dataset within this established transcriptomic framework, we performed reciprocal principal component analysis (RPCA)-based mapping. This approach enabled confident assignment of 588 out of 622 Patch-seq cells to consensus MSNs defined by the dissociated reference dataset (Figure S2A-D). Subtype classification utilized a nearest-centroid algorithm, leveraging Pearson correlation of log-transformed, highly variable gene expression values. Joint analysis of Patch-seq and dissociated datasets using t-distributed stochastic neighbor embedding (t-SNE)^47,48^ revealed that Patch-seq MSNs comprehensively span all eight D1-MSN and eight D2-MSN subtypes (Figure 1A and 1B; Figure S2E). An independent and transcriptomic hierarchy-agnostic RPCA analysis assigned 97.3% of highly consistent cells to the same major subtypes (Figure 1C). Furthermore, the expression profiles of key marker genes and MSN subtype proportions were highly concordant between Patch-seq and dissociated datasets (Figure 1D). Together, these results establish that the Patch-seq dataset provides robust and comprehensive coverage of MSN subtypes in the NAc.

**Figure 1.**
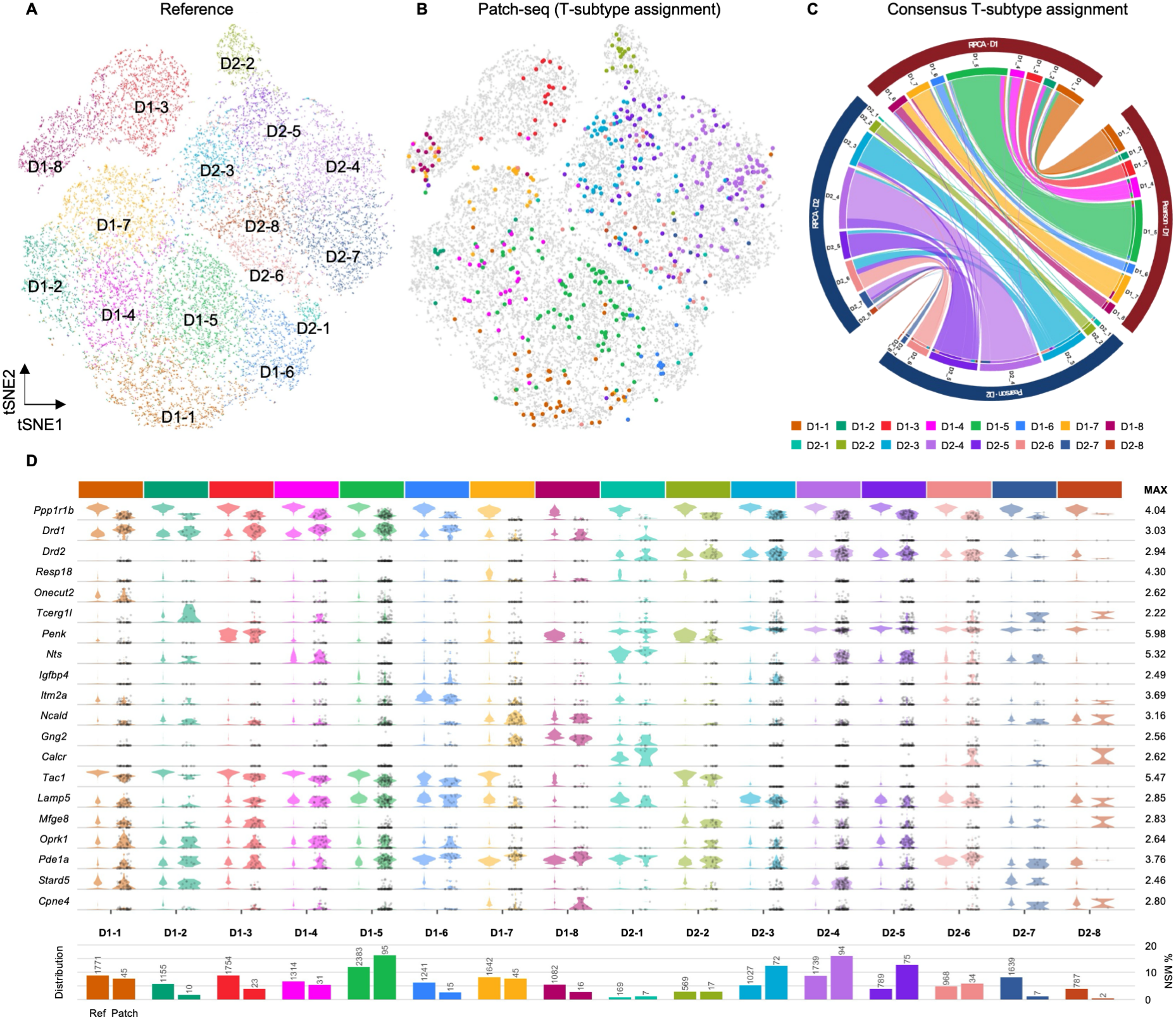
Transcriptomic Analysis of scRNA-Seq Data Obtained from Patch-Seq Mouse MSNs. (A) t-SNE projection of 20,029 reference MSN populations^46^, colored by 16 transcriptomic subtypes. (B) Projection of 588 Patch-seq MSNs onto the reference embedding, colored by predominant Pearson-centroid subtype assignment across 500 bootstrap replicates; reference cells are shown in grey. (C) Chord diagram comparing Pearson and RPCA classifications of MSNs at the transcriptomic subtype level. Ribbon widths indicate cell numbers, and colors correspond to reference subtypes. Outer sectors group types as D1- and D2-MSNs; inner sectors define 16 MSN subtypes per method. (D) Paired violin plots illustrate marker-gene expression across MSNs, D1-MSNs, D2-MSNs, interneurons, and 16 MSN subtypes. Reference MSNs (left) and Patch-seq MSNs (right) are shown using consistent color coding. Expression values are library-normalized within each dataset and scaled to the maximum across all genes. Semi-transparent points indicate individual neurons. Bottom bars denote source-specific subtype proportions, with neuron counts annotated above. Subtype color coding is consistent across all panels. See also Figures S1-S2.

### Electrophysiological Diversity of Mouse MSNs

To define the electrophysiological diversity of mouse nucleus accumbens (NAc) MSNs, we performed complementary unsupervised clustering analyses using 18 transformed and standardized electrophysiological features from 494 quality-controlled recordings (Figure S3). Graph-based clustering (GC) using the first three principal components (PCs) identified five electrophysiological classes (E-types), visualized in t-SNE space (Figure 2A). Independently, Ward.D2 hierarchical clustering (HC) of the same cells also resolved five major classes (Figure 2B). Comparison of the two classifications revealed substantial agreement, with 450 of 494 cells (91.09%) receiving matching assignments after cluster-label alignment (Figure 2C). These cells were designated GC–HC consensus cells and used for subsequent analyses. To assess the reproducibility of the consensus taxonomy, we performed nested cross-validation using a class-weighted linear support vector machine (SVM) trained on the same 18 features. The classifier achieved 92.00% accuracy, 93.20% balanced accuracy, and a 92.05% macro-F1 score in out-of-fold predictions (Figure 2D). Projection of the 450 consensus cells onto the fixed t-SNE embedding revealed five distinct populations: E1 (n = 142), E2 (n = 160), E3 (n = 45), E4 (n = 61), and E5 (n = 42) (Figure 2E).

**Figure 2.**
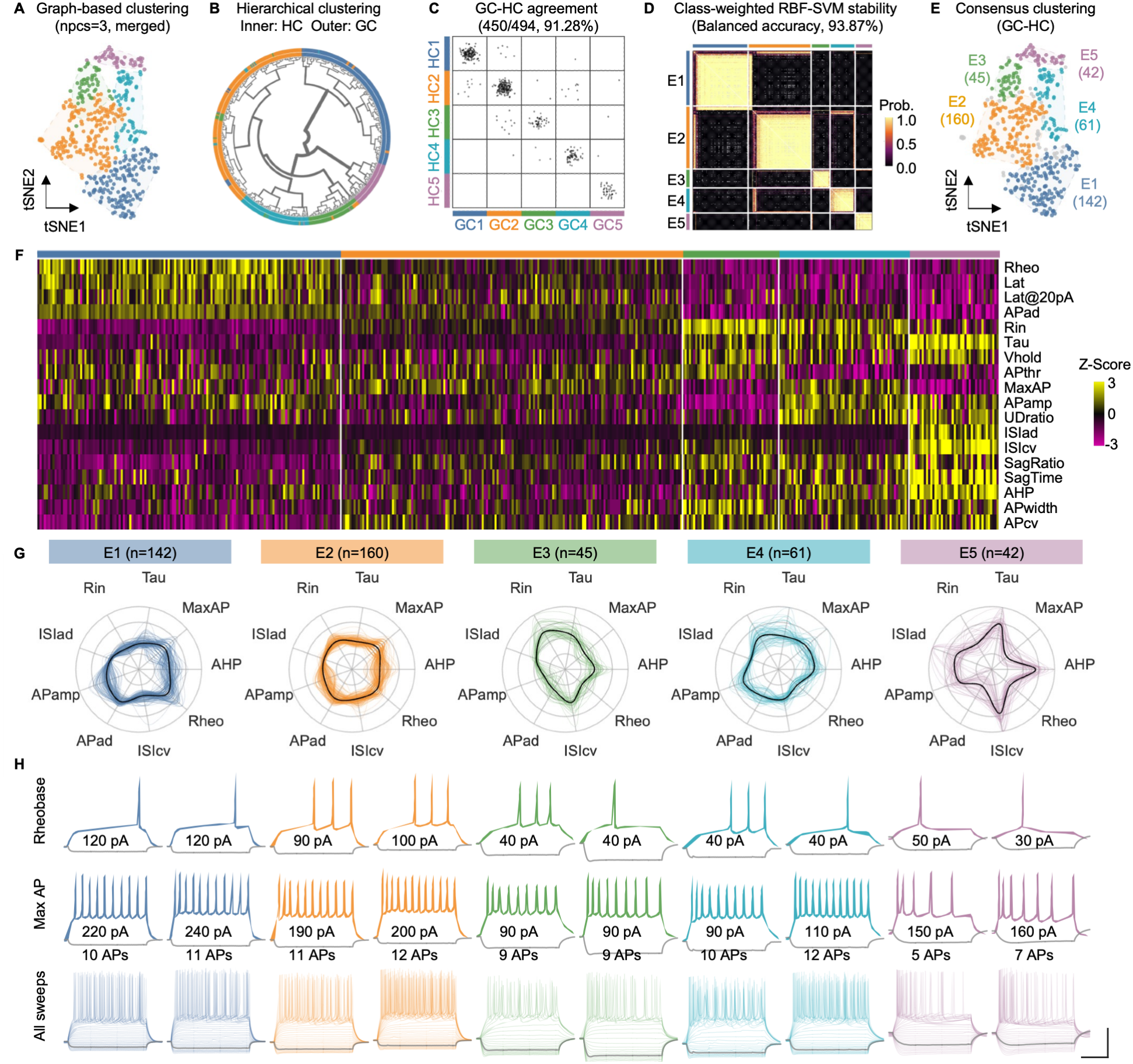
Electrophysiological Diversity of Mouse MSNs. (A) t-SNE projection of graph-based clustering (GC) for 493 individual mouse MSNs based on electrophysiological features reveals five distinct clusters (E-clusters). (B) Circular Ward.D2 hierarchical-clustering dendrogram of the same cells. The inner ring indicates the five hierarchical-clustering (HC) classes, and the outer ring indicates the five merged GC classes. (C) Cell-level contingency matrix quantifies agreement between HC and GC assignments; 450 of 493 MSNs (91.3%) were concordantly classified. (D) Supervised validation of the consensus assignment performed using a class-weighted linear support vector machine trained on 18 predefined electrophysiological features. Rows correspond to cells grouped by consensus E-type, columns indicate predicted classes, and color denotes the out-of-fold, Platt-scaled class probability (0 = black, 1 = pale yellow). (E) Fixed t-SNE coordinates of the 450 GC–HC consensus cells, colored by consensus E-type: E1, blue (n = 142); E2, orange (n = 160); E3, green (n = 45); E4, cyan (n = 61); and E5, mauve (n = 42). (F) Heatmap of the 18 frozen electrophysiological features across consensus cells, grouped by E-type. Feature values were processed using the frozen minimum-shift, column-sum normalization, log1p transformation, and feature-wise Z-score standardization procedure. Colors represent lower values (magenta), the cohort mean (black), and higher values (yellow); displayed values are bounded at Z = −3 and 3. Feature abbreviations are Rheo, rheobase; Lat, latency; Lat@20pA, latency measured at rheobase +20 pA; APad, action-potential amplitude adaptation; Rin, input resistance; Tau, membrane time constant; Vhold, holding membrane potential; APthr, action-potential threshold; MaxAP, maximum number of action potentials; APamp, action-potential amplitude; UDratio, upstroke-to-downstroke ratio; ISIad, interspike-interval adaptation; ISIcv, interspike-interval coefficient of variation; SagRatio, sag ratio; SagTime, sag time; AHP, afterhyperpolarization; APwidth, action-potential width; and APcv, action-potential coefficient of variation. (G) Radar plots of nine selected standardized electrophysiological features: Tau, MaxAP, AHP, Rheo, ISIcv, APad, APamp, ISIad, and Rin. Pale colored lines represent individual cells, and dark outlines represent the feature-wise median for each E-type. No confidence or interquartile intervals are shown. All E-types share the same feature order, angular positions, and radial Z-score scale. E1–E5 colors are consistent across all panels. (H) Representative current-clamp recordings from two cells per E-type. For each cell, the upper row overlays the rheobase response with the response to a −70 pA reference current step. The middle row overlays the lowest-current sweep eliciting the maximum recorded number of action potentials with the same −70-pA reference response. The lower row shows all recorded current-step responses together with the −70-pA reference response. Depolarizing responses are shown in the corresponding E-type color, whereas the −70-pA reference response is shown in neutral gray. Traces are aligned to current-step onset and plotted using common time and membrane-potential scales. See also Figures S3-S6.

We next characterized the electrophysiological profiles underlying the five E-types. Standardized feature values revealed distinct class-associated patterns across the 18 features, encompassing membrane properties, intrinsic excitability, action-potential characteristics, firing adaptation, and membrane response kinetics (Figure 2F). Mapping individual feature Z scores onto the fixed t-SNE embedding further revealed spatially distributed patterns of electrophysiological properties across the five E-type regions (Figure S5). Analyses of original-scale measurements confirmed significant overall and pairwise differences among E-types across multiple physiological dimensions following correction for multiple comparisons (Figure S5). Thus, the five E-types exhibit distinct multivariate electrophysiological profiles rather than being defined by a single physiological feature.

To identify the features contributing to E-type discrimination, we performed recording-day-grouped permutation analysis using a class-weighted Extra Trees classifier. Across 50 train–test splits of the 450 consensus cells, all 18 features contributed to classification, although their relative importance varied (Figure S6A). Consistent with distributed feature contributions, removing the two or five highest-ranked features progressively reduced mean held-out balanced accuracy from 0.86 to 0.80 and 0.75, respectively, whereas retaining only the three lowest-ranked features yielded an accuracy of 0.35 (Figure S6B). We next examined class-specific feature contributions in 441 consensus cells with strict D1 or D2 transcriptomic identities. Complementary distance-based attribution and leave-one-feature-out (LOFO) silhouette analyses identified features associated with the separation of individual E-types from the remaining classes (Figure S6C). Features supported by both positive distance contributions and positive LOFO silhouette losses, with recording-day-bootstrap confidence intervals excluding zero, were considered robust class–feature associations. These analyses demonstrate that E-type discrimination depends on multiple electrophysiological features, with their contributions varying across classes.

Finally, comparison of nine selected electrophysiological features highlighted differences in the overall profiles of the five E-types, as illustrated by individual-cell distributions and class-specific median radar plots (Figure 2G). Representative current-clamp recordings from two cells per E-type further illustrated differences in rheobase responses, maximal action-potential output, and firing patterns across current-step protocols (Figure 2H). Together, these findings establish a reproducible five-class electrophysiological taxonomy of mouse NAc MSNs, supported by agreement between independent unsupervised clustering approaches, cross-validated classification, and distinct multivariate physiological profiles. This framework provides a foundation for investigating how electrophysiological organization relates to other dimensions of MSN cellular identity.

### Mouse MSN Electrophysiological Diversity Transcends D1/D2 Identity

To determine how transcriptomic D1/D2 identity relates to electrophysiological organization, we examined 441 cells with concordant D1 or D2 assignments among the 450 GC–HC consensus neurons. Both populations were represented across all five electrophysiological classes (E1–E5), although their distributions differed: D1 cells were enriched in E1 and E5, whereas D2 cells predominated in E2–E4 (Figure 3A). Neither transcriptomic population mapped exclusively to a single class in the fixed electrophysiological embedding (Figure 3B). Rank-3 transcriptomic-to-electrophysiological reduced-rank regression (T–E RRR) revealed partially shifted covariance domains in transcriptomic space but substantial overlap in electrophysiological space (Figure 3C), indicating that D1/D2 identity does not fully account for electrophysiological variation.

**Figure 3.**
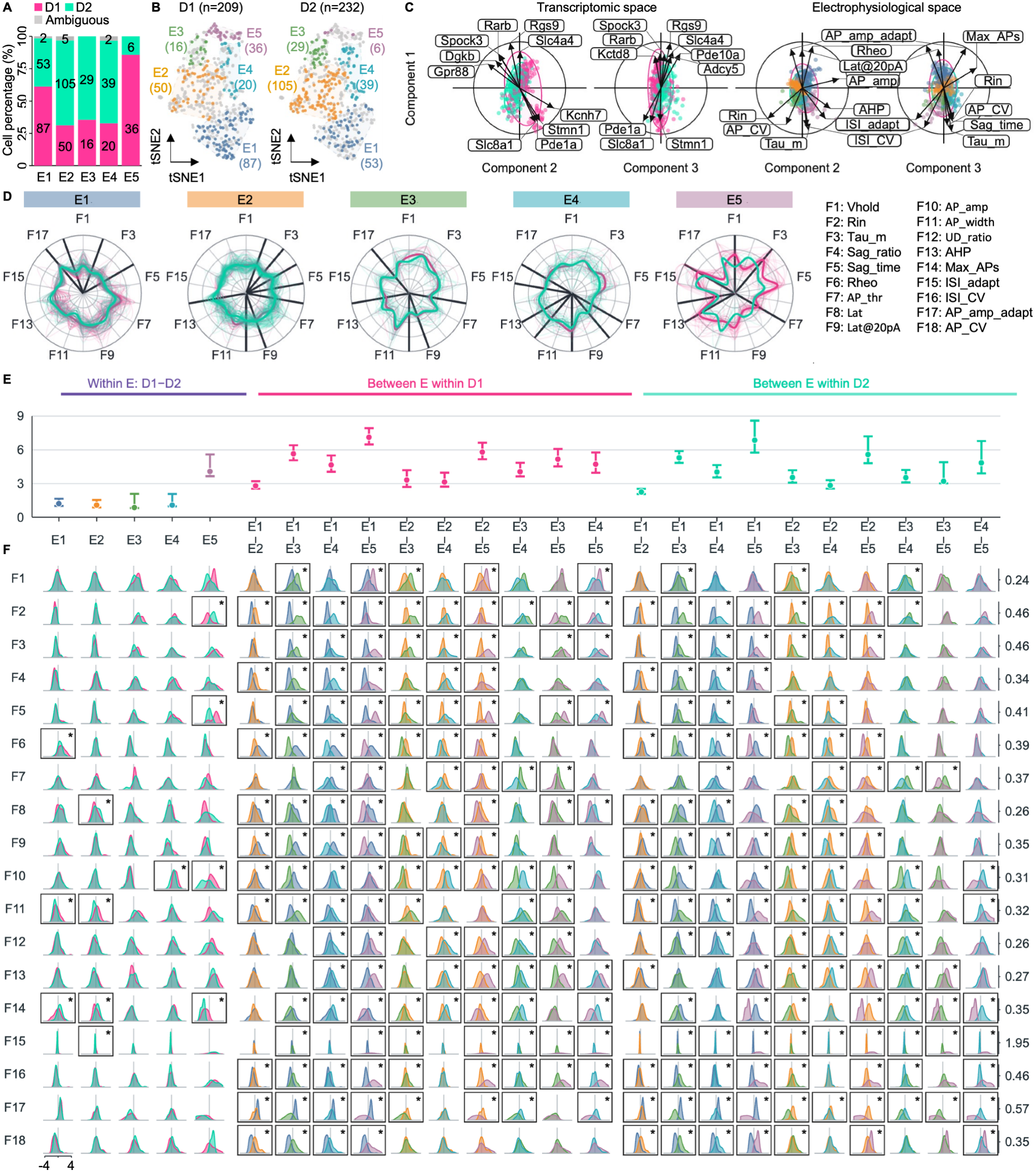
Electrophysiological Diversity of Mouse MSNs Transcends Dopamine D1/D2 Receptor Identity. (A) Distribution of transcriptomic identity across the five E-classes (E1–E5). Stacked bars show the percentages and numbers of D1 (magenta), D2 (teal), and transcriptomically ambiguous cells within each class. The complete HC–GC consensus cohort comprised 450 cells (E1, n = 142; E2, n = 160; E3, n = 45; E4, n = 61; and E5, n = 42). (B) Distribution of strict D1 and D2 cells in the fixed electrophysiological t-SNE embedding, stratified by transcriptomic identity. Each point represents an individual cell and is colored by consensus electrophysiological class (E1, blue; E2, orange; E3, green; E4, cyan; and E5, purple). Both panels show the same embedding coordinates and axis limits; Numbers indicate the cell counts for each class. (C) Rank-3 transcriptomic-to-electrophysiological reduced-rank regression (T–E RRR) in 441 strict-identity cells. The predictor and response matrices comprised 20 transcriptomic principal components (derived from 1,000 highly variable genes) and 18 electrophysiological features, respectively. Latent components 1–3 are shown for both spaces. Transcriptomic projections are colored by D1/D2 identity and electrophysiological projections by consensus E-class. Black vectors indicate gene and electrophysiological feature loadings, respectively. Ellipses represent 90% bivariate covariance regions for D1 and D2 cells. RRR was fitted to the complete cohort for descriptive visualization only, not predictive evaluation. (D) Radar plots showing the distributions of 18 frozen electrophysiological-feature Z scores for D1 (magenta) and D2 (teal) cells within each E class. Thin lines represent individual cells, thick lines indicate medians, and shaded regions denote the 25^th^–75^th^ percentiles. All panels share the same feature order (F1–F18) and radial scale. Thick black axes highlight robust class-associated features supported by centroid separation and leave-one-feature-out silhouette analysis, with bootstrap confidence intervals above zero. Z scores use the frozen standardization defining E1–E5, without class-specific rescaling. (E and F) Multivariate separation across 25 prespecified comparisons. The upper panel (E) shows Euclidean distances between group centroids in the shared 18-dimensional electrophysiological feature space, including within-class D1–D2 comparisons (5) and pairwise E-class comparisons among D1 (10) and D2 (10) cells. Large points indicate observed distances, and whiskers represent 95% confidence intervals from 5,000 recording-day cluster-bootstrap replicates. Colors denote E class, D1 (magenta), and D2 (teal) comparisons. The lower panel (F) shows overlaid Gaussian kernel-density estimates for the two groups across 18 electrophysiological features (F1–F18). Features were independently Z-scored across 441 strict-identity cells for these analyses, without altering the frozen standardization defining E1–E5. Densities share a common vertical normalization within each feature row; right-side values indicate row-specific half-maximum densities. Black boxes and asterisks indicate comparisons meeting both criteria: Benjamini–Hochberg-adjusted *P* < 0.05 and recording-day-bootstrap 95% confidence intervals for Hedges’ g excluding zero. Hedges’ g represents the standardized difference between the first- and second-listed groups. *P* values were obtained using two-sided OLS contrasts with recording-day-clustered CR1 standard errors and adjusted separately across the three comparison families. Bootstrap resampling treated recording days as sampling units. The cohort comprised 441 cells across 158 recording days, with no missing feature values. Abbreviations: AP, action potential; AHP, afterhyperpolarization; CV, coefficient of variation; GC, graph-based clustering; HC, hierarchical clustering; ISI, interspike interval; OLS, ordinary least squares; RRR, reduced-rank regression; t-SNE, t-distributed stochastic neighbor embedding.

We next characterized electrophysiological profiles within and across transcriptomic populations. Radar plots and distance-based analyses revealed class-associated patterns across electrophysiological features (Figure 3D). Euclidean centroid distances quantified D1–D2 separation within each E class and differences among E classes within D1 and D2 populations across 25 prespecified multivariate comparisons (Figure 3E). Feature-wise analyses further identified electrophysiological properties associated with these contrasts, supported by recording-day-clustered statistical inference and bootstrap confidence intervals (Figure 3F). Together, these findings demonstrate that electrophysiological classification captures an additional dimension of NAc MSN diversity beyond canonical D1/D2 transcriptomic identity.

### Morphological Diversity of Mouse MSNs

Previous genetic labeling studies have established that D1- and D2-MSNs possess morphometric differences in the dorsal striatum, including variations in dendritic length, primary branch number, and dendritic segment organization^35,36,49^. Nevertheless, robust and reproducible morphological classification requires the integration of multiple morphometric criteria, with differential weighting of select features to optimize cell-type discrimination^50^. To systematically define MSN morphological phenotypes and establish a standardized, objective classification, we quantified 22 morphological features from 187 Patch-seq MSN reconstructions. Of these, ten biologically interpretable features spanning complementary morphological domains were selected for subsequent analysis (Figure S7). Graph-based clustering (GC) identified four distinct morphological classes in t-SNE space (Figure 4A). Independently, hierarchical clustering (HC) resolved four corresponding groups, with 96.8% agreement between the two classifications (Figures 4B and 4C). Pairwise co-clustering probabilities across 500 HC subsamples further supported the stability of the morphological organization (Figure 4D; Figure S8). Based on concordant assignments, 181 neurons were classified into four morphological classes: M1 (n = 66), M2 (n = 23), M3 (n = 61), and M4 (n = 31), whereas six discordantly classified neurons were excluded from subsequent analyses (Figure 4E).

**Figure 4.**
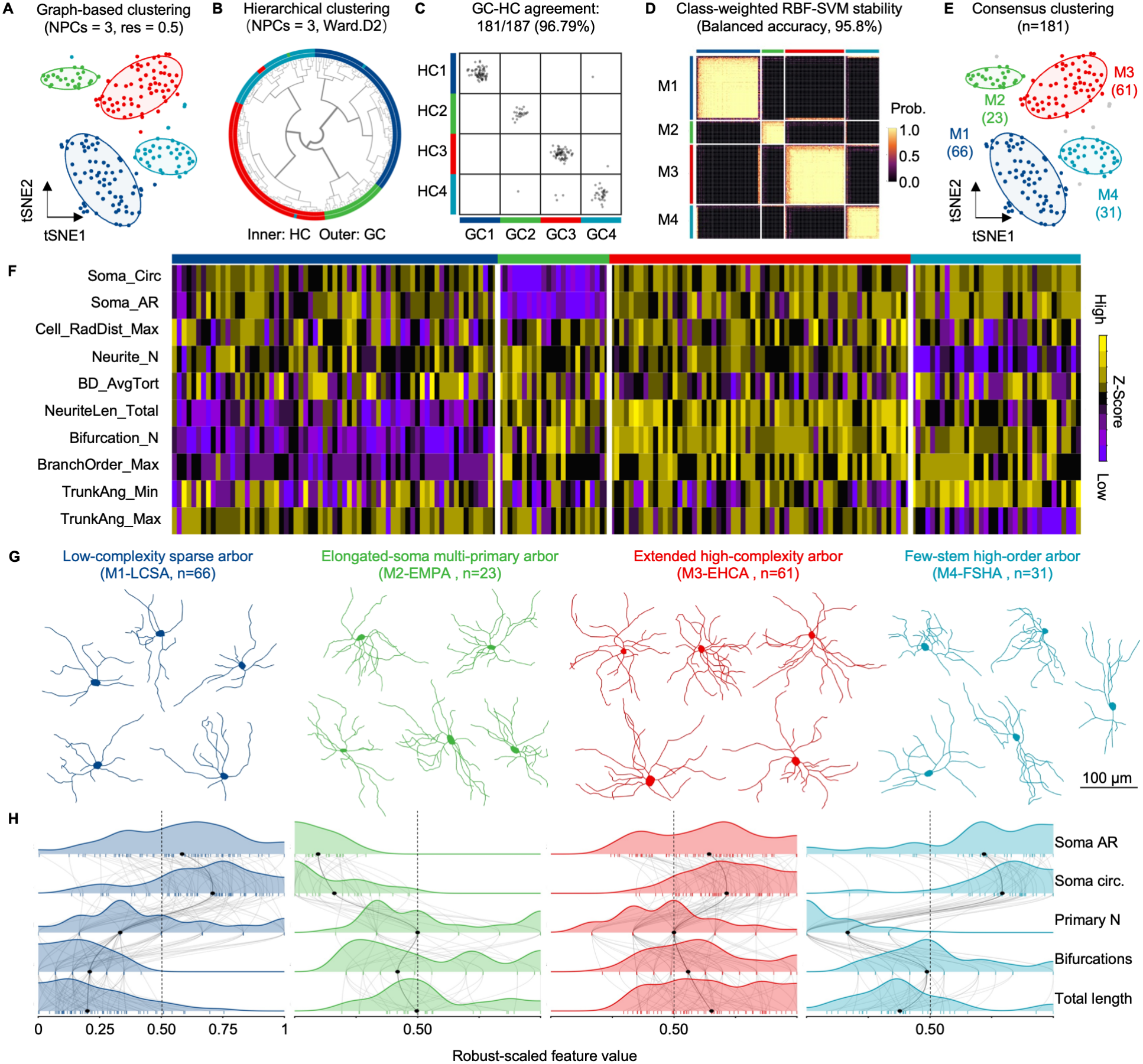
Morphological Diversity of Mouse MSNs. (A) t-SNE projection of graph-based clustering (GC) reveals four distinct morphological clusters (M-clusters) among 187 reconstructed mouse MSNs. (B) Circular dendrogram from hierarchical clustering (HC) displays relationships among MSNs, with inner rings denoting four HC clusters and outer rings indicating matched GC classes. (C) Assignment matrix quantifies agreement (96.8%) between HC and GC methods. (D) Pairwise co-clustering probabilities across 500 hierarchical-clustering subsamples, with cells ordered by morphological class (M class). (E) t-SNE projection showing the four morphological classes (M1, n = 66; M2, n = 23; M3, n = 61; M4, n = 31) based on concordant assignments between the two clustering methods. The six discordant cells are shown in gray. Colored ellipses indicate the distributions of cells assigned to each morphological class. (F) Cell-level Z scores for the ten morphological features, grouped by M class. Purple and yellow indicate lower and higher feature values, respectively; the color scale ranges from −2 to 2. (G) Representative neuronal reconstructions from each morphological class. (H) Within-class distributions of five morphological features displayed on a common 0–1 scale. Shaded ridges indicate feature distributions, colored ticks represent individual cells, black points indicate medians, and gray curves connect measurements from the same cell. See also Figures S7-S10.

We next examined the morphological features distinguishing the four classes. Mapping cell-level Z scores onto the fixed t-SNE embedding revealed distinct spatial distributions of individual features across M-class territories (Figure 4F; Figure S9). Analysis of original-scale measurements confirmed significant differences among M1–M4 across multiple morphological features, with pairwise differences assessed using multiple-comparison-corrected tests (Figure S9). To identify features driving M-class discrimination, we performed recording-day-grouped permutation analysis. Feature importance varied substantially, indicating unequal contributions to classification (Figure S10A). Progressive removal of the highest-ranked features reduced mean held-out balanced accuracy from 0.92 to 0.71 and 0.64 after removing the top two and five features, respectively, whereas the three lowest-ranked features alone yielded an accuracy of 0.37 (Figure S10B). Complementary distance-based attribution and leave-one-feature-out silhouette analyses identified class-specific features contributing to M-class separation. Bootstrap resampling of intact recording-day groups further established robust class–feature associations supported by both approaches (Figure S10C). Representative neuronal reconstructions illustrated the distinct structural characteristics of each morphological class (Figure 4G). Comparison of five selected morphological features further highlighted class-associated distributions and relationships among individual measurements (Figure 4H). Together, these analyses establish four reproducible morphological classes among mouse NAc MSNs, characterized by distinct multivariate profiles and supported by convergent clustering, hierarchical resampling, and feature-attribution analyses.

### Mouse MSN Morphological Diversity Transcends D1/D2 Identity

To determine how morphological organization relates to transcriptomic D1/D2 identity, we examined 181 MSNs assigned to four HC–GC consensus morphological classes (M1–M4), including 168 cells with strict D1 or D2 identity. Both transcriptomic populations were represented across all four classes, although their relative distributions differed (Figure 5A). Neither D1 nor D2 identity mapped exclusively to a single class in the frozen t-SNE embedding (Figure 5B). Consistently, rank-3 transcriptomic-to-morphological reduced-rank regression (T–M RRR) revealed overlapping D1/D2 covariance domains in morphological space (Figure 5C).

**Figure 5.**
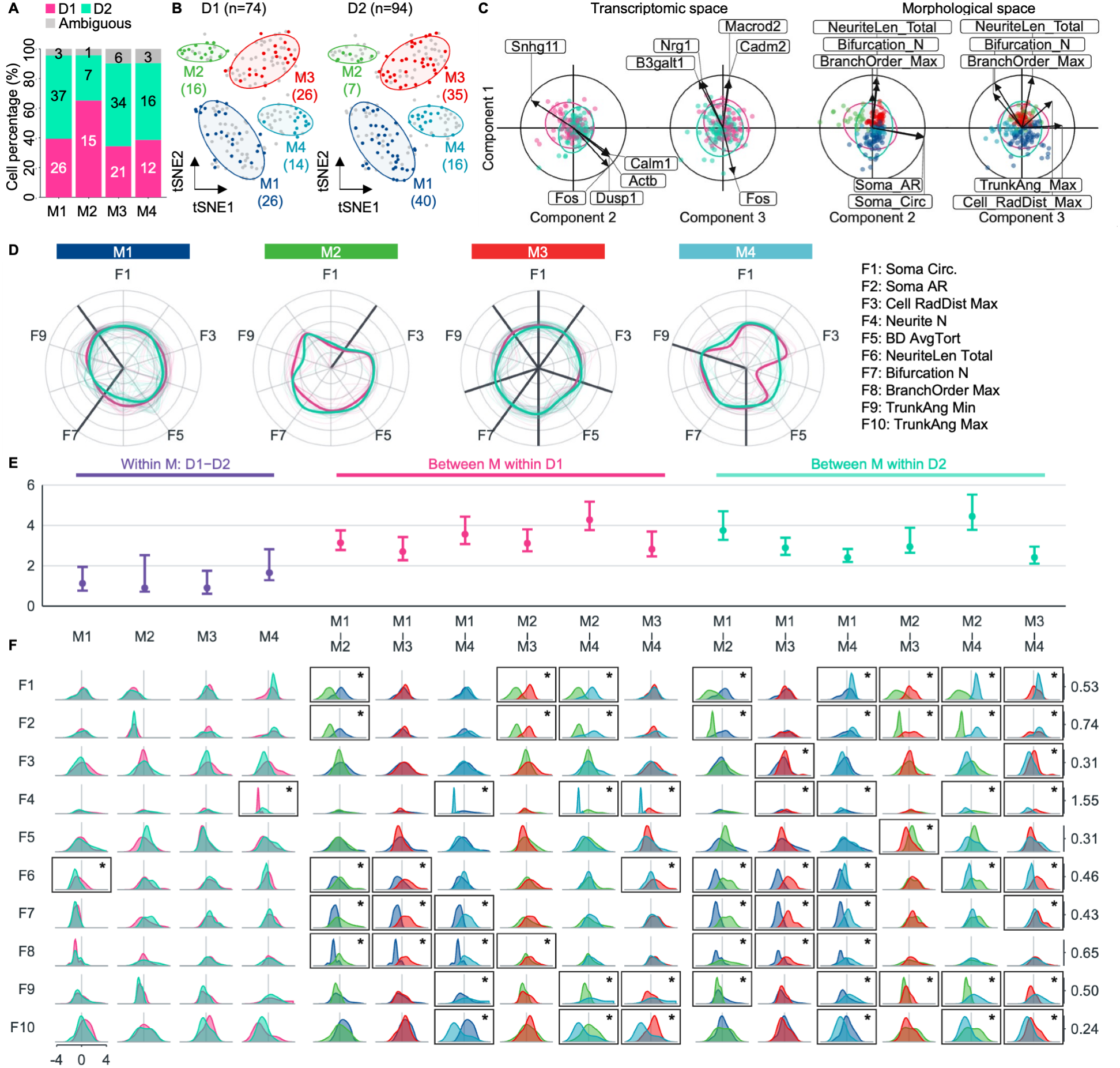
Morphological Diversity of Mouse MSNs Transcends Dopamine D1/D2 Receptor Identity. (A) Distribution of strict D1 (magenta) and D2 (green) identities across the four morphological classes (M1–M4). Gray indicates the 13 cells included in the 181-cell HC–GC consensus cohort that did not meet the strict D1/D2 identity criterion. Numbers indicate cell counts. (B) Frozen morphological t-SNE embedding stratified by strict transcriptomic identity. Individual cells are colored by morphological class (M1–M4); labels indicate cell counts for each morphological class and D1/D2 group. The same embedding coordinates and axis limits are used in both panels. (C) Rank-3 transcriptomic-to-morphological reduced-rank regression (T–M RRR) fitted to 168 strict-identity cells, using 20 transcriptomic PCs derived from 1,000 variable genes to predict ten morphological features. Transcriptomic (first two plots) and morphological response (last two plots) projections show component 1 versus components 2 and 3. Points are colored by D1/D2 identity or morphological class, respectively. Arrows indicate gene and morphological feature loadings, and ellipses represent group dispersion. (D) Morphological feature profiles of D1 and D2 cells within each M class. Thin lines represent individual cells; thick lines indicate medians, and shaded regions show interquartile ranges of transformed Z scores. F1–F10 denote morphological features. Black radial axes highlight robust M-class-associated features identified across all 187 cells, not D1/D2 differences. (E) Euclidean distances between group centroids in ten-dimensional morphological space. Comparisons include D1 versus D2 within each M class (purple) and pairwise M-class comparisons within D1 (magenta) and D2 (green). Points indicate observed distances; whiskers show 95% bootstrap confidence intervals (5,000 replicates), with cells from the same recording day resampled as a single unit. (F) Feature-level distributions for prespecified comparisons. Gaussian kernel-density estimates show group distributions for each morphological feature, independently Z-scored across the 168-cell cohort. This analysis-specific standardization does not alter the frozen M1–M4 taxonomy. Densities were normalized within each feature. Outlines and asterisks indicate comparisons meeting both criteria: recording-day-clustered OLS with Benjamini–Hochberg-adjusted q < 0.05 and a 95% recording-day-bootstrap confidence interval for the effect size excluding zero.

We next quantified morphological variation within and across transcriptomic populations. The four M-classes exhibited distinct multivariate profiles across ten morphological features (Figure 5D). Centroid-distance analysis quantified D1–D2 separation within each M-class and differences among M-classes within D1 and D2 populations (Figure 5E). Feature-level analyses further identified individual morphological properties associated with these contrasts, supported by recording-day-clustered statistical tests and bootstrap confidence intervals (Figure 5F). Together, these findings establish that morphological diversity extends beyond canonical D1/D2 identity, with the M-classes capturing an additional dimension of mouse NAc MSN organization.

### Morpho-Electric Diversity of Macaque MSNs

Recent research studied morpho-electric diversity and specialization of neuronal cell types in the primate striatum and generated multimodal Patch-seq data linking transcriptomic identity with morphological and electrophysiological properties in the macaque striatum^44^. To determine whether the cellular diversity observed in mouse NAc MSNs extends to primate striatum, we independently characterized electrophysiological and morphological organization in macaque MSNs from the caudate (Ca), putamen (Pu), and nucleus accumbens (NAc). Analysis of 390 neurons with complete measurements across 19 electrophysiological features identified four major classes through graph-based clustering (GC) and Ward hierarchical clustering (HC) (Figure 6A–C). The two approaches showed strong agreement, with 368 of 390 cells (94.36%) receiving concordant assignments: E1 (n = 59), E2 (n = 133), E3 (n = 57), and E4 (n = 119). Donor-grouped supervised co-prediction across 500 held-out validations further supported the stability of these electrophysiological assignments (Figure 6D). The four consensus classes exhibited distinct distributions in the t-SNE embedding and differentiated multivariate electrophysiological profiles across the ten representative features and the complete 19-feature set (Figure 6E–G).

**Figure 6.**
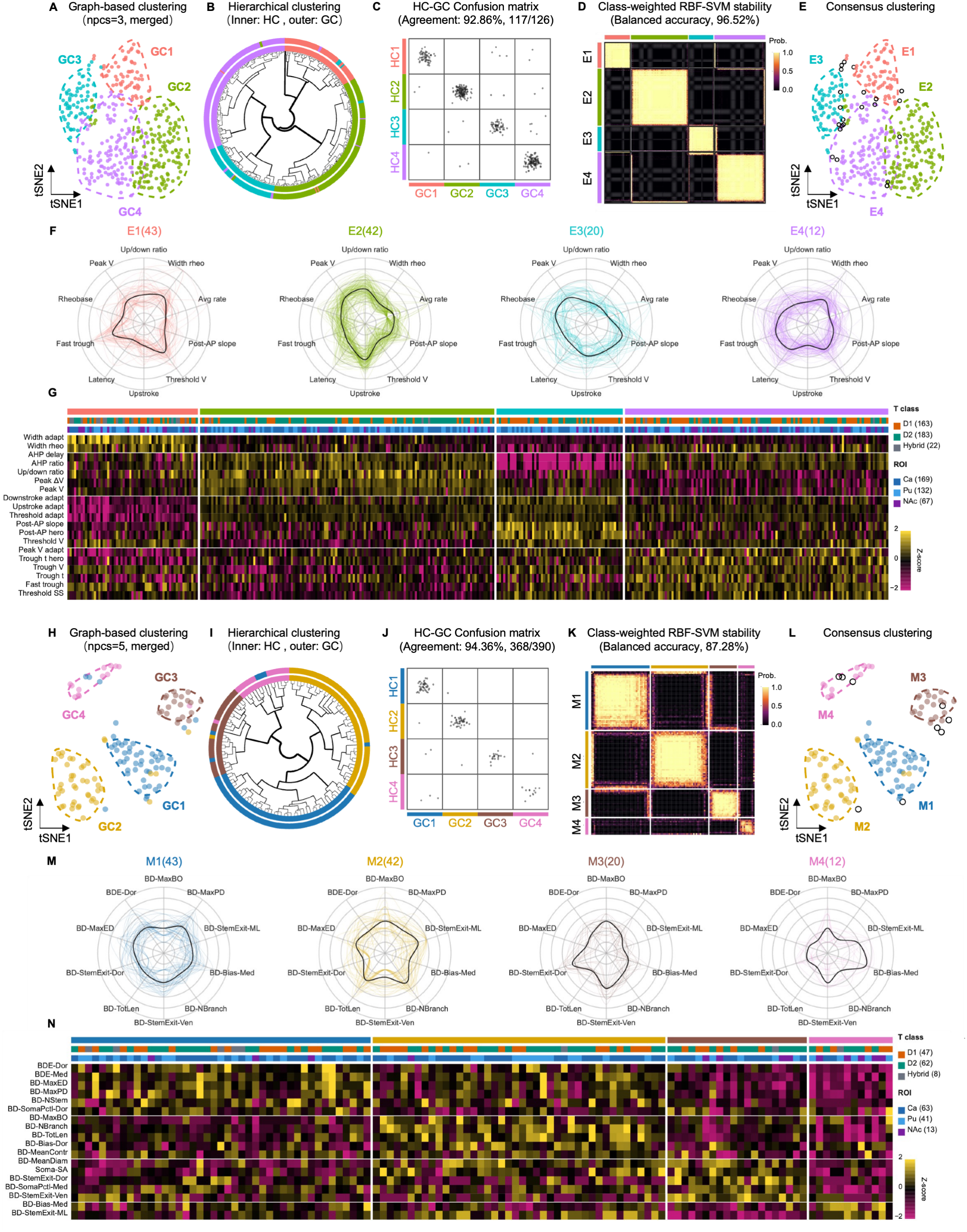
Morpho-Electric Diversity of Macaque MSNs. (A–G) Electrophysiological diversity. (A) Graph-based clustering visualized by t-SNE. (B) Ward hierarchical dendrogram with hierarchical clustering (HC) and merged graph-based clustering (GC) assignments shown in the inner and outer rings, respectively. (C) Cell-level concordance between HC and GC, identifying 368 consensus cells (94.36%) across four classes: E1 (n = 59), E2 (n = 133), E3 (n = 57), and E4 (n = 119). (D) Supervised co-prediction matrix across 500 donor-grouped held-out validations using a class-weighted RBF-SVM. Off-diagonal entries indicate pairwise co-prediction frequencies; diagonal entries indicate cell-level classification accuracy. (E) Consensus cells projected onto t-SNE, with dashed outlines indicating descriptive class regions. (F) Profiles of ten selected standardized electrophysiological features. Pale curves represent individual cells, shaded regions indicate interquartile ranges, and black curves indicate medians. (G) Heatmap of 19 electrophysiological features across consensus cells. Z scores are clipped to −2 to 2. Annotation tracks indicate E class, transcriptomic identity (D1, orange; D2, teal; Hybrid, gray), and anatomical region (Ca, blue; Pu, light blue; NAc, purple). (H–N) Morphological diversity. (H) Graph-based clustering visualized by t-SNE. (I) Ward hierarchical dendrogram with HC and merged GC assignments shown in the inner and outer rings, respectively. (J) Cell-level concordance between HC and GC, identifying 117 consensus cells (92.86%; adjusted Rand index = 0.825). (K) Supervised stability across 500 donor-grouped held-out validations using a class-weighted RBF-SVM and PC1–PC5. Off-diagonal entries indicate pairwise co-prediction frequencies; diagonal entries indicate cell-level classification accuracy. Mean within-class and between-class co-prediction probabilities were 0.810 and 0.085, respectively; pooled out-of-fold balanced accuracy was 87.3%. (L) Consensus cells projected onto t-SNE, with dashed outlines indicating descriptive class regions. (M) Profiles of ten selected standardized morphological features, showing individual cells (pale curves), interquartile ranges (shaded regions), and class medians (black curves). (N) Heatmap of 18 morphological features across consensus cells. Z scores are clipped to −2 to 2. Annotation tracks indicate M class, transcriptomic identity, and anatomical region.

We next examined morphological organization in macaque MSNs. Of 486 eligible profiles, 126 cells had complete measurements across 18 nonredundant somatic and dendritic features. GC identified 13 communities that were merged into four classes based on correspondence with the Ward.D2 HC solution (Figure 6H and I). The two clustering approaches showed strong agreement, with 117 of 126 cells (92.86%; adjusted Rand index, 0.825) receiving concordant assignments (Figure 6J). Donor-grouped supervised validation further supported the reproducibility of these assignments, yielding a mean within-class co-prediction probability of 0.810, compared with 0.085 between classes, and a pooled repeated out-of-fold balanced accuracy of 87.3% (Figure 6K). The 117 consensus neurons comprised four morphological classes: M1 (n = 43), M2 (n = 42), M3 (n = 20), and M4 (n = 12) (Figure 6L). The four morphological classes exhibited distinct multivariate profiles across ten representative features, as illustrated by class-specific median radar plots and individual-cell distributions (Figure 6M). The complete 18-feature heatmap further revealed class-associated patterns of somatic and dendritic properties across the consensus population (Figure 6N). Together, these findings establish independently derived electrophysiological and morphological taxonomies of macaque striatal MSNs, supported by concordant clustering and donor-grouped supervised validation.

### Morpho-Electric Diversity of Macaque MSNs Transcends D1/D2 Identity

To determine how canonical D1/D2 transcriptomic identities relate to primate MSN diversity, we examined their distributions across independently defined electrophysiological and morphological classes. Both D1 and D2 cells were represented across all four consensus electrophysiological classes (E1–E4), alongside hybrid cells (Figure 7A). Visualization of all 390 complete electrophysiological profiles likewise showed that D1 and D2 cells were distributed across the electrophysiological landscape rather than segregating into discrete populations (Figure 7B). Rank-3 reduced-rank regression (RRR) in 346 consensus D1/D2 cells revealed overlapping projections in transcriptomic and electrophysiological spaces, indicating that D1/D2 identity captures only part of the variation in electrophysiological properties (Figure 7C). Consistent with this result, the 19-feature profiles showed substantial within-group variability and overlap between D1 and D2 populations (Figure 7D). Centroid-distance analysis further quantified D1–D2 separation within each E class relative to separation among E classes within each transcriptomic population (Figure 7E). These findings indicate that electrophysiological classes are not uniquely specified by D1/D2 identity.

**Figure 7.**
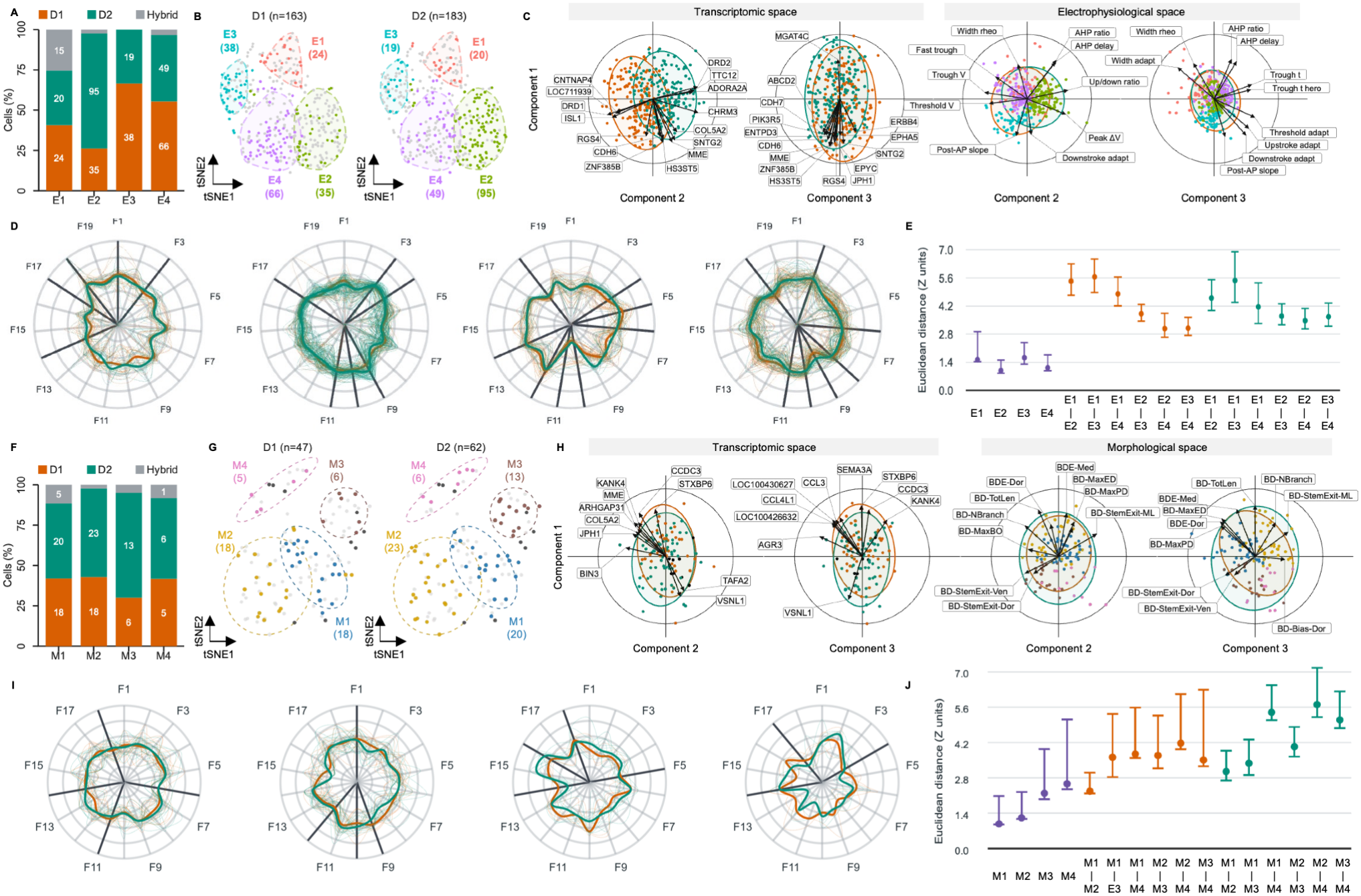
D1 and D2 Transcriptomic Identities Span Macaque Electrophysiological and Morphological Classes. (A) Transcriptomic composition of 368 cells assigned to four frozen HC–GC consensus electrophysiological classes (E1–E4) from 390 cells with complete electrophysiological profiles. Stacked bars indicate the percentage of D1 (orange), D2 (teal), and Hybrid (gray) cells within each class. Numbers indicate cell counts. (B) t-SNE embedding of the 390 cells with complete electrophysiological profiles, stratified by consensus transcriptomic identity. D1 (n = 163) and D2 (n = 183) cells are shown separately. Individual cells are colored by electrophysiological class (E1, coral; E2, green; E3, cyan; and E4, violet). Dashed outlines indicate descriptive 80% class regions. (C) Rank-3 transcriptomic-to-electrophysiological reduced-rank regression (T–E RRR) in 346 D1/D2 consensus cells, excluding 22 Hybrid cells. Transcriptomic predictor and electrophysiological response projections show components 1 versus 2 and 1 versus 3. Points are colored by transcriptomic identity and electrophysiological class, respectively. Vectors indicate selected variable loadings, and ellipses represent descriptive 90% bivariate regions. (D) Electrophysiological profiles of the 19 frozen features in the same 346 D1/D2 consensus cells. Pale curves represent individual cells; thick curves indicate feature-wise medians, and shaded regions indicate the 25th–75th percentiles. (E) Euclidean distances between group centroids in electrophysiological feature space. Comparisons include D1 versus D2 within each E class (purple) and pairwise E-class comparisons within D1 (orange) and D2 (teal). Points indicate observed distances; error bars show 95% percentile confidence intervals from 1,000 donor-level bootstrap resamples. (F) Transcriptomic composition of 117 cells assigned to four frozen HC–GC consensus morphological classes (M1–M4) from 126 complete morphological reconstructions. Stacked bars indicate the percentage of D1 (orange), D2 (teal), and Hybrid (gray) cells within each class; conventions follow (A). (G) t-SNE embedding of all 126 cells with complete morphological reconstructions, stratified by consensus transcriptomic identity. D1 (n = 47) and D2 (n = 62) cells are shown separately. Individual cells are colored by morphological class (M1, blue; M2, ochre; M3, brown; and M4, pink). Dashed outlines indicate descriptive 80% class regions. (H) Rank-3 transcriptomic-to-morphological reduced-rank regression (T–M RRR) fitted to all 117 HC–GC consensus cells, including eight Hybrid cells. Transcriptomic and morphological response projections, variable loading vectors, and descriptive 90% bivariate regions follow the conventions in (C). (I) Morphological profiles of the 18 frozen features in the 109 D1/D2 consensus cells. Pale curves represent individual cells; thick curves indicate feature-wise medians, and shaded regions indicate the 25^th^–75^th^ percentiles. (J) Euclidean distances between group centroids in morphological feature space. Comparisons include D1 versus D2 within each M class and pairwise M-class comparisons within D1 and D2. Points indicate observed distances; error bars show 95% percentile confidence intervals from 5,000 attempted donor-level bootstrap resamples (4,910–5,000 valid replicates per contrast). Electrophysiological feature definitions (D): F1–F9, action-potential width, fast-trough voltage, peak-to-threshold voltage difference, peak voltage, post-AP membrane-potential slope, threshold voltage, time to trough, trough voltage, and upstroke-to-downstroke ratio, respectively, at rheobase; F10–F11, afterhyperpolarization (AHP) delay and AHP-delay ratio following the five-spike response; F12–F13, post-AP membrane-potential slope and time to trough in the hero sweep; F14–F18, AP downstroke, peak-voltage, threshold-voltage, upstroke, and width adaptation ratios, respectively; F19, AP threshold voltage during short-square stimulation. Morphological feature definitions (I): F1–F2, basal dendrite dorsal and medial bias; F3, number of basal dendrite stems; F4–F5, dorsal and medial extent; F6, maximum branch order; F7–F8, maximum Euclidean and path distances; F9, mean contraction; F10, mean diameter; F11, number of branches; F12–F13, dorsal and medial soma percentiles; F14–F16, medial–lateral, dorsal, and ventral stem-exit fractions; F17, total basal dendrite length; F18, soma surface area. See also Figure S11.

A similar pattern emerged for morphological diversity. Both D1 and D2 identities were represented across the four consensus morphological classes (M1–M4), together with a smaller hybrid population (Figure 7F). Their distribution across the 126 complete morphological reconstructions showed no one-to-one correspondence between transcriptomic identity and morphological class (Figure 7G). Rank-3 RRR in the 117 consensus cells, including Hybrid cells, revealed overlapping transcriptomic-to-morphological projections (Figure 7H). Likewise, the 18-feature profiles of the 109 D1/D2 cells showed variation within and across transcriptomic groups (Figure 7I). Centroid-distance analysis quantified the separation of D1 and D2 populations within M classes and of M classes within each transcriptomic population (Figure 7J).

To resolve the feature-level differences underlying these patterns, we compared individual electrophysiological and morphological features across transcriptomic and within-transcriptomic class contrasts (Figure S11). Of the tested feature–contrast combinations, 145 of 304 electrophysiological and 86 of 288 morphological comparisons met both significance criteria (Benjamini–Hochberg-adjusted q < 0.05 and donor-bootstrap 95% confidence intervals for Hedges’ g excluding zero). Differences were observed both between D1 and D2 cells within individual classes and among classes within each transcriptomic population. Together, these findings demonstrate that electrophysiological and morphological classifications capture dimensions of macaque MSN diversity that extend beyond canonical D1/D2 identity, supporting a multidimensional organization of primate striatal MSNs.

## DISCUSSION

Our multimodal Patch-seq analysis of rodent and primate striatum challenges the prevailing framework that associates dopamine receptor identity with distinct intrinsic phenotypes of MSNs. Although previous studies have established extensive transcriptomic heterogeneity among MSNs^46,51–55^, the canonical framework has generally linked D1- and D2-MSN identity to distinct molecular, anatomical, morphological, and physiological properties^11^. Here, we show that dopamine receptor identity does not rigidly constrain intrinsic electrophysiological or morphological properties. Instead, both D1- and D2-MSNs encompass broad and overlapping distributions of morpho-electric phenotypes, revealing substantial cellular diversity within each receptor-defined population. Notably, this overlap extends across mouse and macaque striatum and across dorsal and ventral striatal regions. These findings identify a conserved feature of striatal cellular organization: dopamine receptor identity and intrinsic morpho-electric phenotype represent related but non-equivalent dimensions of neuronal identity.

### Striatal Morpho-Electric Diversity Transcends D1/D2 Identity

Extensive transcriptomic heterogeneity among striatal MSNs have been documented^46,51,52,54^, identifying molecular subdivisions that extend beyond the classical D1/D2 classification. Extending this multidimensional view of MSN diversity, we identified five electrophysiological phenotypes and four morphological phenotypes among mouse MSNs by integrating multiple intrinsic cellular features. Complementary analytical approaches further supported this finding: unsupervised clustering identified distinct electrophysiological and morphological phenotypes, whereas supervised machine learning demonstrated that these phenotypes could be predicted from morpho-electric features. Despite this diversity, D1- and D2-MSNs exhibited remarkably similar distributions across these phenotypes, with substantial overlap in most individual features (Figure 3). These results show that although D1- and D2-MSNs may differ in specific cellular properties and signaling mechanisms, their intrinsic morpho-electric phenotypes do not conform to a simple binary organization. More broadly, our findings support an approach to neuronal classification that integrates molecular identity with quantitative cellular phenotypes, recognizing that a single molecular marker does not fully capture a neuron’s intrinsic properties.

Previous studies have reported that D2-MSNs exhibit shorter total dendritic lengths, fewer primary dendrites, and fewer dendritic branch points than D1-MSNs^35,36,49,56^. Several studies have also found greater intrinsic excitability in D2-MSNs, reflected in higher firing rates in response to depolarizing current injections^35,57–59^. Although these findings highlight differences in specific cellular properties, individual measurements may not capture the multidimensional organization of MSN phenotypes, which are better characterized by combinations of morphological and electrophysiological features^60,61^ (Figures S6 and S10). Moreover, the differences reported across studies may depend on sampling strategies, experimental conditions, anatomical regions, and the features examined.

### Implications for Striatal Circuit Organization and Function

The absence of clear morpho-electric segregation between D1- and D2-MSNs raises important questions about how molecular identity relates to the functional organization of striatal circuits. The classical model associates D1-MSNs predominantly with the direct pathway and D2-MSNs with the indirect pathway, linking these pathways to opposing influences on action selection and reinforcement^11–13,16^. However, accumulating evidence indicates that the relationships among receptor identity, circuit connectivity, and behavioral function are more complex and context dependent than this simplified framework suggests.

In the NAc, the classical direct/indirect pathway framework does not map neatly onto D1/D2 receptor identity: D1-MSNs project to both the ventral tegmental area (VTA) and ventral pallidum (VP), whereas D2-MSNs also project directly to the VP^28,62^. Moreover, activation of either population can promote reward- or aversion-related behaviors, depending on the pattern of neuronal recruitment and the downstream circuits engaged^28,62^. In the dorsal striatum, D1- and D2-MSNs can be coactivated during movement^20–27^, and neurons expressing either receptor can contribute to behavioral processes that extend beyond strictly opposing functional roles^29–31,33^. Together, these findings challenge a rigid binary framework in which dopamine receptor identity alone determines neuronal phenotype or behavioral function. Instead, striatal function likely emerges from interactions among molecular identity, intrinsic cellular properties, projection architecture, and behavioral context. Our findings add an intrinsic cellular dimension to this more nuanced view of striatal organization. The overlap between D1- and D2-MSN morpho-electric phenotypes, together with evidence that receptor identity alone does not fully specify pathway organization, suggests that molecular identity should not be used as a proxy for the complete functional properties of an individual MSN. Rather, the behavioral consequences of MSN activity are likely shaped by the interaction between cellular properties and the input-output architecture of the circuits in which neurons participate.

Consistent with this perspective, Studies have shown that NAc neurons defined by distinct combinations of afferent inputs and efferent projections can exert differential effects on motivated behaviors^28,63,64^. For example, projections from basolateral amygdala-recipient NAc neurons to VTA GABAergic or lateral hypothalamic glutamatergic neurons have been implicated in reward seeking, whereas paraventricular thalamus-recipient NAc neurons projecting to lateral hypothalamic GABAergic neurons can promote aversive responses^64^. These findings highlight the importance of circuit-specific connectivity in shaping behavioral outcomes. Future studies integrating Patch-seq with projection-specific labeling, synaptic connectivity mapping, and in vivo activity measurements could determine whether particular morpho-electric phenotypes are associated with distinct input-output architectures or patterns of behavioral recruitment. Such approaches would clarify how molecular identity, intrinsic neuronal properties, and circuit connectivity jointly shape striatal contributions to movement, reward, addiction, and neuropsychiatric disorders.

### Conserved Morpho-Electric Organization Across Striatal Regions and Species

The striatum exhibits substantial anatomical and functional heterogeneity. The dorsal striatum contributes to action selection, motor control, and reinforcement learning, whereas the ventral striatum, including the NAc, is involved in motivation, reward processing, and the integration of affective and contextual information^37–39,65^. Despite these differences, principles derived largely from studies of the dorsal striatum have often been generalized across striatal territories. Our analysis directly tests the extent to which the relationship between dopamine receptor identity and intrinsic morpho-electric phenotype generalizes across regions and species. In the mouse NAc, D1- and D2-MSNs exhibited extensive overlap in their intrinsic morpho-electric properties. Analyses of independent macaque datasets revealed a similar pattern in both dorsal striatum and NAc, indicating that this relationship is not restricted to a single species or anatomical territory (Figures 6 and 7). The convergence of these findings supports a conserved principle of striatal cellular organization: dopamine receptor identity does not impose a rigid separation of intrinsic morpho-electric phenotypes. This result is particularly notable given the distinct behavioral functions of dorsal and ventral striatal circuits and the evolutionary differences between rodents and primates.

These observations underscore the value of cross-species cellular comparisons. Rodent models have been indispensable for dissecting the molecular and circuit mechanisms underlying striatal function^39,66^, but the extent to which cellular organizational principles generalize to primates remains an important question. By reproducing the central morpho-electric finding in independent macaque datasets, our study provides evidence that the limited correspondence between dopamine receptor identity and intrinsic neuronal phenotypes is not unique to rodents. Importantly, conservation of this relationship does not imply that all aspects of MSN organization are identical across species or regions. Rather, a shared pattern of morpho-electric overlap can coexist with species- and region-specific differences in molecular programs, connectivity, and circuit function.

### Limitations and Future Directions

Our study has several limitations. First, we focused on intrinsic electrophysiological and morphological properties, which do not capture other neuronal features, including receptor signaling, synaptic integration, connectivity, and activity during behavior. Second, Patch-seq profiles depend on experimental conditions, sampling strategies, and the features analyzed. Although complementary analytical approaches support our conclusions, differences in individual properties or unmeasured dimensions may remain. Third, the macaque analyses used independent datasets, and differences in experimental design and data acquisition may limit direct cross-species comparisons. Harmonized protocols and systematic sampling will help resolve subtle regional and species-specific differences. Finally, future studies integrating transcriptomics, MSN phenotypes, projection-defined connectivity, and in vivo activity will be essential to elucidate the mechanisms linking molecular identity, intrinsic properties, and striatal circuit function.

In summary, our work redefines the cellular taxonomy of the striatum and provides a foundation for mechanistic studies of basal ganglia function and dysfunction. By showing that MSN diversity extends beyond the dichotomy of dopamine receptor expression, we open new avenues to dissect the cellular substrates of striatal computation and their dysregulation in neurological and neuropsychiatric disease.

## ACKNOWLEDGEMENTS

We thank Dr. Yungang Lu (MD Anderson Cancer Center) for assistance with establishing the Patch-seq technical platform; Drs. Junzhan Jing and Xiaolong Jiang (Baylor College of Medicine) for their assistance with data analysis and Patch-seq techniques; Dr. Ming Hu (Baylor College of Medicine) for assistance with data analysis; and Dr. Jasper Heinsbroek for insightful discussions of the manuscript. This work was supported by grants from the National Institutes of Health (NIH; R01NS124141 and R01DA056673, L.L) and the University of Alabama at Birmingham (L.L).

## AUTHOR CONTRIBUTIONS

X.X., Q.W., J.L., and L.L. conceived and designed the study; X.X. performed Patch-seq experiments; J.L. performed neuronal morphological reconstructions; J.L., X.X. and C.Y. prepared cDNA libraries; Q.W. analyzed the data and prepared the figures; C.Y. maintained animal colonies and provided experimental support; L.L. wrote the manuscript with input from Q.W. and X.X.; L.L. supervised all aspects of the project.

## DECLARATION OF INTERESTS

The authors declare no competing interests.

## AI DECLARATION

During the preparation of this manuscript, the authors used ChatGPT to improve readability and to assist with code drafting. Following the use of this tool, the authors reviewed and edited the content as necessary and take full responsibility for the accuracy and integrity of the published work.

## METHODS

### Mouse Patch-seq data generation and transcriptomic analysis

#### Animals

All animal procedures were approved by the Institutional Animal Care and Use Committee (IACUC) at the University of Alabama at Birmingham and conducted in accordance with institutional and NIH guidelines. Male and female wild-type C57BL/6J (n = 286), Drd1-Cre;Ai14 (n = 138), and A2a-Cre;Ai14 (n = 217) mice (postnatal day 28–50) were used for Patch-seq experiments. The A2a-Cre driver line specifically targeted D2-type medium spiny neurons (MSNs) and excluded cholinergic interneurons^67^. Drd1-Cre (stock no. 040188), A2a-Cre (040186), and Ai14 (007914) mouse lines were obtained from The Jackson Laboratory. Animals were group-housed under controlled temperature (68-72°F), humidity (40-60%), and a 12-hour light/dark cycle (lights on at 6:00 a.m.).

#### Brain Slice Preparation

Acute coronal brain slices (300 μm) containing the nucleus accumbens (NAc) were prepared from adult mice using a modified protocol^68^. Mice were deeply anesthetized with 3% isoflurane and euthanized by decapitation. Brains were rapidly removed and placed in ice-cold, oxygenated N-methyl-D-glutamine (NMDG) cutting solution (93 mM NMDG, 93 mM HCl, 2.5 mM KCl, 1.2 mM NaH2PO4, 30 mM NaHCO3, 20 mM HEPES, 25 mM glucose, 5 mM sodium ascorbate, 2 mM thiourea, 3 mM sodium pyruvate, 10 mM MgSO4, 0.5 mM CaCl2; pH 7.35; Sigma-Aldrich). Slices were cut using a Leica VT1200 microtome at coordinates defined by the Allen Brain Atlas. After sectioning, slices were incubated at 34.0 ± 0.5°C for 10-15 min in oxygenated NMDG solution, then transferred to artificial cerebrospinal fluid (ACSF; 125 mM NaCl, 2.5 mM KCl, 1.25 mM NaH2PO4, 25 mM NaHCO3, 1 mM MgCl2, 15 mM glucose, 2 mM CaCl2; pH 7.4; Sigma-Aldrich) for 30 min. Slices recovered in ACSF equilibrated with 95% O2/5% CO2 at room temperature for ≥1 h before use. For electrophysiological recordings, slices were continuously perfused with oxygenated ACSF in a recording chamber.

#### Patch-seq Recording Procedures

Whole-cell patch-clamp recordings from NAc neurons were performed as previously described^69^. Borosilicate glass pipettes (3-5 MΩ; Sutter Instruments, B200-116-10), pulled with a P-1000 puller (Sutter), were filled with 0.1-0.3 µL intracellular solution (110 mM K-gluconate, 4 mM KCl, 10 mM HEPES, 0.5 mM EGTA, 4 mM Mg-ATP, 0.3 mM Na3-GTP, 5 mM Na2 phosphocreatine, 0.5% biocytin [Sigma-Aldrich], 0.24 U/µL RNase inhibitor [Takara], pH 7.25 with KOH). The internal solution was adjusted to be 10-15 mOsm higher than ACSF to promote biocytin diffusion and facilitate nucleus extraction. Pipettes were mounted on a Multiclamp 700B amplifier (Molecular Devices) and PatchStar micromanipulator (Scientifica). Signals were digitized at 10 kHz and filtered at 2 kHz (Bessel) with a Digidata 1550B interface (Molecular Devices) and analyzed offline with Clampfit 11.2 and Patchview v0.3.3. After seal formation and break-in, neurons were stimulated with 600-ms current steps (-150 pA to 240 pA, 10 pA increments). Cells with seal resistance >1 GΩ and access resistance <30 MΩ were included; access resistance was monitored and recordings excluded if it varied by >15%. Neurons were recorded for 15-25 min to allow biocytin diffusion into distal processes and axons.

#### Morphological Recovery

Morphological recovery of recorded neurons and light microscopic examination were performed according to established protocols^70^, optimized for rigor and reproducibility. Immediately following whole-cell recordings, brain slices were fixed in a solution containing 2.5% glutaraldehyde and 4% paraformaldehyde in 0.1 M phosphate buffer at 4 °C for 10-14 days. Slices were then incubated with Streptavidin AlexaFluor 488 (1:1000; Invitrogen S-11223) overnight to reveal cell morphology. Recovered neurons were captured using a Laser Scanning Confocal Microscope (LSCM, Zeiss LSM 880, Germany) with a 63x oil immersion objective and manually reconstructed using Neurolucida (MBF Bioscience). Cells with incomplete or non-auditable reconstructions were excluded from all analyses, resulting in a final cohort of 187 cells.

#### RNA Sequencing of Patched Cells

Following patch-clamp recording, negative pressure was applied to aspirate the cellular contents (1-5 min; reduced soma confirmed visually). Cell morphology and access resistance were continuously monitored to ensure membrane integrity and minimize extracellular contamination; the nucleus was typically retrieved. Pipette contents were expelled into 0.2 ml PCR tubes containing 4 μl lysis buffer (Takara, 634894). RNA was reverse-transcribed and amplified to full-length cDNA using the Smart-Seq v4 Ultra Low Input RNA Kit (Takara, 634894) per manufacturer’s instructions. cDNA quality was assessed using an Agilent Bioanalyzer 2100. Samples with ≥1 ng total cDNA (in 15 μl) and mean fragment size >1,500 bp were advanced to sequencing. Sequencing was performed on an Illumina NovaSeq X Plus (1 million reads/library). Of 1,399 patched cells were archived prior to analysis, leaving 1,349 cells. Pre-library cDNA QC was completed for 999 cells; 643 were sequenced, and two low-coverage libraries were removed, yielding 641 profiles for reference-based mapping.

#### Transcriptomic Data Quality Control

We implemented label-independent transcriptomic quality control by profiling 254 genes, selecting the top 15 genes enriched in each broad reference population while excluding mitochondrial, ribosomal, and technical genes and removing duplicates. For each query cell, Pearson correlations were computed between its log-normalized expression and each reference population centroid. As a complementary diagnostic, we also correlated each query with population centroids projected onto the first five principal components (PCs) of the QC panel. For both diagnostics, the maximum correlation to a neuronal population determined risk tier: > 0.50 (good), 0.40-0.50 (low risk), and < 0.40 (high risk). By the Pearson diagnostic, 630, 9, and 2 cells were classified as good, low risk, and high risk, respectively; the five-PC diagnostic identified 623, 3, and 15 cells in the same categories. The combined audit classified 622 profiles as good and flagged 19 as at risk. Risk flags were maintained as explicit QC annotations and not replaced by the mapping-stability criterion described below.

#### Mouse MSN Subtype Assignment

Cell identities were determined using reciprocal principal-component analysis (RPCA) as implemented in Seurat 5.4.0. Highly variable genes were selected by reference-only dispersion filtering, yielding 1,070 genes, of which 1,029 were present and variable in the query set. Reference and query data were independently log-normalized, scaled, and subjected to PCA. The number of principal components (PCs) was varied systematically from 10 to 30 in steps of two. For each setting, FindTransferAnchors was run with the following parameters: reduction = ‘rpca’, k.anchor = 5, k.filter = 200, k.score = 30, max.features = 200, l2.norm = TRUE, scale = FALSE, and 50 Annoy trees. Transfer weights were set using k.weight = min(50, number of anchors) and sd.weight = 1. Random seeds were set as 20260713 + nPC. The ten solutions generated using 12-30 PCs were retained for consensus analysis; the 10-PC solution was excluded due to insufficient anchors. A cell was assigned a stable root identity if its mapped broad class remained unchanged across the retained PC scans, resulting in 588 stable MSNs and 34 stable interneurons. Nineteen cells changed root identity across parameter settings and were labeled as root-fluctuating. Subsequent MSN subtype analyses used only the 588 stable MSNs.

Subtype prediction was performed by calculating Pearson correlations to reference subtype centroids^46^. The reference atlas included 47,576 cells, 21,359 neurons and 26,217 non-neural cells. Among neurons, there were 12,342 D1-MSNs, 7,687 D2-MSNs, and 1,330 interneurons. To normalize gene expression, raw counts for each cell were divided by the cell’s library size, scaled to 10,000, and log-transformed as ln(1 + normalized count). Reference and query datasets were normalized independently, and the selection of reference markers and variable genes excluded all query-derived information. Candidate gene panels included the top 100-2,000 reference-only dispersion-ranked genes. Five-fold subtype-stratified reference cross-validation was used to compare panel sizes. The final panel contained the top 750 reference genes; after removing 29 genes with zero variance in the query, 721 genes remained. For each query cell, Pearson correlations across these genes were computed against all 16 subtype centroids, assigning the subtype with the highest correlation.

Prediction uncertainty was quantified with 500 bootstrap replicates (random seed 20260715). Each replicate sampled 721 genes with replacement, recalculated the correlation vector, and recorded the top-ranked subtype. The primary label was defined as the modal bootstrap subtype. Confidence was measured as the fraction of replicates supporting that label and categorized as high (≥ 0.75), moderate (0.50 to < 0.75), or inconsistent (< 0.50). An independent RPCA subtype transfer using the same top 750 panel and PCs 1-16 served as a cross-method concordance analysis and did not replace the modal Pearson label.

#### t-SNE Visualization of the Transcriptomic Data

For the final MSN reference-plus-query visualization, reference and query embeddings were aligned with IntegrateEmbeddings using PCs 1-16 and k.weight = 30. The aligned PCs were concatenated and standardized. Barnes-Hut t-SNE (Rtsne 0.17) was run across a 4 × 4 grid of perplexity (15, 30, 50, 80) and learning rates (100, 200, 500, 1,000). All runs used theta = 0.5, 1,000 iterations, early exaggeration = 12, an exaggeration switch at iteration 250, eight threads, and random seed 20260716. Initialization used the first two standardized PCs, rescaled so that the maximum coordinate standard deviation was 10-4.

Parameter selection was guided by 30-nearest-neighbour diagnostics. The composite score was 0.45 × PC-neighbor preservation + 0.30 × query subtype-label support + 0.25 × reference subtype purity. Perplexity 50 and learning rate 500 maximized this composite and were used for the final embedding. t-SNE coordinates were only used for visualization; all identity and subtype assignments were performed in the original expression or RPCA spaces.

### Computational analysis of electrophysiology and morphology and statistical methods

#### Study Design and Analytical Framework

Electrophysiological and morphological phenotypes were analyzed independently to derive data-driven classifications of mouse and macaque striatal MSNs. Electrophysiological classes are denoted as E classes and morphological classes as M classes. Class discovery was conducted independently of transcriptomic identity, anatomical region, or other biological annotations. Transcriptomic information was incorporated only after phenotypic classifications were finalized, either as an annotation or through cross-modal reduced-rank regression (RRR).

For each modality, Ward hierarchical clustering (HC) and shared-nearest-neighbor graph clustering (GC) were applied to a fixed principal component representation. Graph labels were aligned to the hierarchical solution via a dataset-specific mapping, and cells with concordant GC and HC assignments defined the GC-HC consensus cohorts used for class-level summaries and, unless otherwise indicated, supervised validation. Low-dimensional embeddings were used solely for visualization and did not inform class assignment. Analytical parameters, input matrices, and class assignments were fixed prior to downstream statistical comparisons, transcriptomic integration, and machine learning validation.

The organization of Methods and reporting conventions was benchmarked against four multimodal Patch-seq studies^44,70–73^. These studies served as methodological precedents for multimodal Patch-seq reporting, frozen phenotype discovery, post hoc transcriptomic annotation, cross-modal RRR, and reproducibility disclosure; they were not used as source accessions for the present mouse dataset unless explicitly stated.

#### Cohort Definition and Quality Control

The Mouse-E cohort comprised 493 cells passing the frozen electrophysiological quality-control (QC) workflow. The Mouse-M cohort was derived from 193 reconstructed cells. Six cells with discordant multivariate positions and reconstruction-level evidence were assigned to the prespecified morphology quarantine, leaving 187 cells with complete measurements for the ten frozen morphological features. This quarantine applied exclusively to morphology analyses and did not affect electrophysiological or transcriptomic eligibility.

Mouse-E QC criteria included maximum action-potential count (>2), rheobase (10–300 pA), holding potential (<−55 mV), action-potential amplitude (>40 mV), action-potential width (≤3 ms), and input resistance (100–1,000 MΩ). Of 549 recordings, 55 failed electrophysiological QC or completeness requirements, leaving 494 with complete candidate-feature measurements. One additional recording was excluded under project-wide exclusion criteria, yielding 493 cells for the frozen E classification. Candidate-feature redundancy and distributional skewness were evaluated using pairwise Pearson correlations and skewness before finalizing the 18-feature panel. These QC and feature-screening analyses were performed before classification and did not redefine the frozen taxonomy.

Macaque cells were obtained from the frozen macaque basal-ganglia Patch-seq release and restricted to MSNs sampled from the caudate, putamen, or nucleus accumbens. Macaque-E eligibility required passing the upstream electrophysiological QC criterion of no more than 50% missingness across assessed features, followed by complete measurements across the final 19-feature panel. This yielded 390 cells (caudate, 181; putamen, 140; nucleus accumbens, 69). Macaque-M classification began with 486 eligible MSN profiles and required complete observations across 18 nonredundant somatic and dendritic measurements, yielding 126 cells from 42 donors. Missing values were not imputed, and extreme observations were retained unless excluded by a prespecified QC criterion.

#### Feature Selection and Preprocessing

##### Mouse-E

Eighteen intrinsic electrophysiological features were selected to capture passive membrane properties, sag responses, spike recruitment and waveform, firing capacity, spike-train timing, and waveform stability. For each feature, the cohort minimum was subtracted, the shifted values were normalized to a column sum of 10,000, and a log(1+x) transformation was applied. Features were subsequently standardized to zero mean and unit sample variance. PCA was fitted to the transformed feature matrix, and the first three principal components (PCs 1–3) defined the frozen classification space. Yeo-Johnson transformation was evaluated only in sensitivity analyses.

##### Mouse-M

Ten nonredundant morphological features were selected: soma circularity, soma aspect ratio, maximum radial distance, number of primary neurites, mean basal-dendrite tortuosity, total neurite length, bifurcation count, maximum branch order, minimum trunk angle, and maximum trunk angle. Total neurite area and volume were excluded because radius calibration differed across acquisition batches. The ten retained features underwent the same minimum-shift, column-sum normalization to 10,000, log(1+x) transformation, and feature-wise standardization used for Mouse-E. PCA was fitted to the 187-cell matrix, and PCs 1–3 defined the frozen morphological classification space.

##### Macaque-E

Nineteen electrophysiological features were selected from the original measurements following audits of missingness, variability, redundancy, and protocol priority. Candidate feature pairs with absolute pairwise-complete Spearman correlation coefficients greater than 0.80 were resolved using a prespecified greedy independent-set procedure. Seven strictly positive ratio variables were log2-transformed. For the remaining 12 variables, the column minimum was subtracted, shifted values were normalized to a column sum of 10,000, and log(1+x) transformation was applied. All 19 features were standardized using the population standard deviation. Full-singular-value-decomposition PCA was fitted to the 390 complete cases. The first three PCs, explaining 54.62% of total variance, defined the frozen classification space.

##### Macaque-M

Eighteen nonredundant somatic and dendritic measurements were retained. Axonal variables, axonal Sholl measurements, axon exit angle, and the derived 3_Sholl_PC1 variable were excluded. Adjusted skewness was calculated across the 126 complete cases. Features with absolute adjusted skewness ≥ 0.5 underwent maximum-likelihood Yeo-Johnson transformation, with the transformation parameter optimized over the range −5 to 5; other features remained on their original scales. Transformed features were standardized using the sample standard deviation, followed by PCA using singular-value decomposition. The first five PCs defined the frozen morphological classification space.

##### Leakage-free preprocessing

For all held-out and resampling analyses, feature transformations, standardization parameters, and PCA were fitted exclusively on training or resampled observations and then applied unchanged to the corresponding held-out observations.

#### Graph-Based and Hierarchical Consensus Classification

Graph-based clustering (GC) and Ward hierarchical clustering (HC) were performed independently within each module’s frozen PCA space. GC and HC labels were aligned by maximum overlap, and cells with identical aligned assignments were designated GC-HC consensus cells. No expert annotation, transcriptomic identity, anatomical region, or donor information was used to modify cluster assignments.

##### Mouse-E

Graph communities were identified using the frozen Seurat graph-clustering workflow at resolution 1.5 and collapsed into five groups using the prespecified merging procedure. HC was performed using Euclidean distance, Ward.D2 linkage, and K = 5. GC-HC agreement was observed in 450 of 493 cells (91.28%), defining five consensus classes (E1–E5) comprising 142, 160, 45, 61, and 42 cells, respectively.

##### Mouse-M

HC was performed using Euclidean distance and Ward.D2 linkage at K = 4. GC used a shared-nearest-neighbor (SNN) graph with 20 neighbors and a pruning threshold of 1/15, followed by Louvain clustering (algorithm 1; resolution, 0.50; 30 starts; 30 iterations; seed, 20260825). GC and HC assignments agreed in 181 of 187 cells (96.79%). The final four-class morphological taxonomy retained the HC-derived labels for all 187 cells (M1–M4: 67, 23, 62, and 35 cells, respectively). Analyses explicitly designated as consensus-based were restricted to the 181 concordant cells.

##### Macaque-E

HC was performed using Euclidean distance and Ward.D2 linkage in PC1–PC3, with K = 4. The parallel SNN graph used 20 neighbors, a pruning threshold of 1/15, and Louvain algorithm 1 (resolution, 3.0; seed, 777), yielding 15 raw graph communities. These communities were mapped surjectively to the four HC groups by maximizing overlap while retaining all four HC classes. GC-HC agreement was observed in 368 of 390 cells (94.36%), defining four consensus classes (E1–E4) comprising 59, 133, 57, and 119 cells, respectively.

##### Macaque-M

HC was performed using Euclidean distance and Ward.D2 linkage in PC1–PC5, with K = 4. GC used an SNN graph with 20 neighbors, a pruning threshold of 1/15, and Louvain algorithm 1 (resolution, 2.3; seed, 777), yielding 13 graph communities. These communities were merged according to their maximum overlap with the HC groups. GC-HC agreement was observed in 117 of 126 cells (92.86%; adjusted Rand index, 0.825), defining four consensus classes (M1–M4) comprising 43, 42, 20, and 12 cells, respectively.

#### Low-Dimensional Displays, Dendrograms, Heat Maps, Radar Plots, and Representative Examples

Low-dimensional embeddings were computed once for each frozen PCA matrix and reused across all class and metadata overlays. For Mouse-E, t-SNE was performed using PCs 1–3 with perplexity 45, early exaggeration 4, PCA initialization, 1,500 iterations, and seed 777. Mouse-M t-SNE used PCs 1–3, perplexity 25, learning rate 50, Barnes-Hut angle 0, PCA initialization, 3,000 iterations, and seed 20260826. Macaque-E t-SNE used PCs 1–3, perplexity 80, early exaggeration 12, automatic learning rate, random initialization, 3,000 iterations, and seed 777. Macaque-M exact t-SNE used PCs 1–5, perplexity 25, 2,000 iterations, and seed 777. For compact visualization, within-class deviations from the HC centroid were multiplied by 0.85. This adjustment was applied exclusively to the display coordinates. Neither t-SNE coordinates nor displayed contours contributed to class assignment.

Circular dendrograms displayed the complete Ward.D2 hierarchical trees, with annotation rings indicating HC and merged-GC assignments. Heat maps displayed Z-scores of the frozen transformed features, with cells ordered by frozen class. Color-scale clipping was applied solely for visualization. Radar plots used a consistent feature order and radial scale within each module. Pale trajectories represented individual cells, thick trajectories represented feature-wise medians, and shaded regions, where shown, represented interquartile ranges. Subsets displayed in selected radar plots were used for visualization only and did not replace the complete feature panels used for classification.

Representative electrophysiological traces and morphological reconstructions illustrated characteristic features of individual classes. These examples were descriptive and were not used to determine class assignments or statistical significance.

#### Transcriptomic Identity and Analysis Cohorts

Transcriptomic D1, D2, and Hybrid identities were assigned independently of electrophysiological (E) and morphological (M) classifications.

##### Mouse

A strict D1/D2 identity required concordant classification by the frozen reference-projection and transcriptomic centroid methods. For Mouse-E, 441 of 450 GC-HC consensus cells met this criterion (209 D1 and 232 D2 cells across 158 recording days). The remaining nine ambiguous cells were retained in class-composition summaries but excluded from D1/D2 comparative analyses. D1/D2 counts across E1–E5 were 87/53, 50/105, 16/29, 20/39, and 36/6, respectively. For Mouse-M, strict identity additionally required a stable D1 or D2 assignment, agreement between reference-projection and Pearson-correlation classifiers, and GC-HC morphological consensus. This yielded 168 cells (74 D1 and 94 D2) across 100 recording-day groups.

##### Macaque

The Macaque-E consensus cohort comprised 163 D1, 183 D2, and 22 Hybrid cells. Hybrid cells were retained in class-composition summaries but excluded from reduced-rank regression (RRR) and effect analyses comparing D1 and D2 populations, yielding 346 cells from 52 donors. The Macaque-M consensus cohort comprised 47 D1, 62 D2, and 8 Hybrid cells from 41 donors. All 117 cells were included in transcriptome-to-morphology RRR, with Hybrid cells analyzed as a separate identity group. D1/D2 comparative analyses excluded Hybrid cells and included 109 cells from 40 donors.

#### Transcriptome-to-Phenotype Reduced-Rank Regression

Reduced-rank regression (RRR) was performed independently for each module to characterize relationships between transcriptomic variation and electrophysiological or morphological phenotypes. RRR did not alter the frozen class assignments. Transcriptomic predictors comprised 20 principal components derived from 1,000 eligible variable genes, and response matrices contained the corresponding frozen transformed phenotype features (18 for Mouse-E, 10 for Mouse-M, 19 for Macaque-E, and 18 for Macaque-M). Predictor and response matrices were centered before model fitting. Ordinary multivariate regression coefficients were estimated, and singular-value decomposition of the fitted response matrix was used to constrain the coefficient matrix to rank 3. Transcriptomic and phenotypic features were projected onto the resulting shared component axes. Gene and phenotype vectors represent Pearson correlations with the shared component scores. Components 1–2 and 1–3 were visualized using descriptive 90% bivariate-normal regions. Component order and signs were model-specific and therefore were not directly comparable across independently fitted RRR models.

##### Mouse-E

RRR used 441 cells with strict D1/D2 identity. Gene expression was normalized to a library size of 10,000, followed by log(1+x) transformation. The 1,000 eligible nontechnical highly variable genes were standardized gene-wise, and the first 20 PCs were used as transcriptomic predictors. The full-data multivariate R² was 0.2958 and was reported as a descriptive measure rather than cross-validated predictive performance.

##### Mouse-M

RRR used 168 cells with strict D1/D2 identity. The label-blind variable-gene set was independently re-ranked within this cohort, and the top 1,000 eligible genes were retained for transcriptomic PCA and RRR.

##### Macaque-E

RRR used 346 stable D1/D2 cells, excluding Hybrid identities. Genes detected in fewer than eight cells, nonvariable or nonfinite genes, technical gene families, and duplicate symbols with lower variance were excluded before selecting the 1,000 most variable genes. The resulting 20 transcriptomic PCs explained 34.72% of total transcriptomic variance.

##### Macaque-M

RRR included all 117 GC-HC consensus cells, including eight Hybrid cells. The 1,000 eligible variable genes and corresponding 20 transcriptomic PCs were used as predictors.

Rank 3 was prespecified for descriptive visualization and was not selected through held-out predictive optimization. Displayed gene and phenotype labels were restricted to features with the largest two-dimensional loading magnitudes; all retained genes and phenotype features remained in the fitted models. RRR ellipses represent descriptive distributional regions rather than confidence intervals or classification boundaries.

#### Class-Level Feature Comparisons

Primary class comparisons were performed using original feature measurements rather than PCA scores. For Mouse-E, the 18 electrophysiological features were compared across E1–E5 using two-sided Kruskal-Wallis tests with tie correction and Benjamini-Hochberg (BH) adjustment across features. All ten pairwise Dunn comparisons were performed with tie correction and Holm adjustment within each feature. Pairwise effect sizes were calculated as |Z|/√450. Differences in dispersion were assessed separately using median-centered Brown-Forsythe tests with BH correction. No observations were excluded as statistical outliers.

For Mouse-M, the ten original morphological features were compared across M1–M4 using two-sided Kruskal-Wallis tests with BH correction across features. Significant omnibus tests were followed by two-sided pairwise Mann-Whitney U tests with BH correction within each feature.

For Macaque-E, the 19 original electrophysiological measurements were compared across the four consensus E classes using two-sided Kruskal-Wallis tests with BH correction across features, followed by pairwise Dunn tests with Holm correction within each feature. Macaque-M used the same testing framework to compare 18 original morphological measurements across M1–M4.

Class-comparison plots display individual observations together with box plots or equivalent distribution summaries. These analyses characterize differences among the frozen classes and were not used to determine or modify class assignments.

#### D1/D2 and Between-Class Phenotype Effects

Prespecified contrasts were designed to distinguish transcriptomic identity effects from electrophysiological or morphological class effects. For Mouse-E, 25 contrasts were tested: D1 versus D2 within each of five E classes and all ten pairwise E-class comparisons separately within D1 and D2 populations. Mouse-M, Macaque-E, and Macaque-M each used 16 analogous contrasts: D1 versus D2 within each of four classes and all six pairwise class comparisons separately within D1 and D2. Contrasts simultaneously changing both phenotype class and transcriptomic identity were not tested. Hedges’ g was calculated with the first named group minus the second.

For Mouse-E and Mouse-M, effect analyses used sensitivity matrices generated by standardizing each raw feature across the corresponding strict D1/D2 cohort. These matrices were distinct from the frozen classification transformations. Macaque-E features were similarly standardized across the 346-cell D1/D2 cohort. Macaque-M analyses used the frozen adaptive-transformation Z-scores derived from the 126-cell complete-case cohort without additional rescaling.

For Mouse-E and Mouse-M, two-sided P values were obtained from ordinary least-squares models with CR1 cluster-robust standard errors at the recording-day level. Recording day served as the mouse-level grouping proxy because animal identifiers were unavailable in the frozen morphology table. Confidence intervals and directional confidence were estimated using 5,000 bootstrap resamples of intact recording-day groups. Macaque-M used the corresponding approach with CR1 donor-clustered standard errors and 5,000 intact-donor bootstrap resamples.

Macaque-E used two-sided cell-level Mann-Whitney U tests with multiple-testing correction. Confidence intervals and directional confidence were estimated separately using 1,000 bootstrap resamples of intact donors; thus, the Macaque-E P values did not explicitly account for donor clustering.

Benjamini-Hochberg adjustment was performed separately within three contrast families: within-class D1/D2 comparisons, between-class comparisons within D1, and between-class comparisons within D2. Effects were designated robust when the family-adjusted P value was below 0.05 and the corresponding cluster-bootstrap 95% confidence interval excluded zero.

Overlapping feature distributions were visualized using Gaussian kernel density estimates with Silverman-type bandwidths. Density plots were descriptive, used consistent scaling within feature rows, and did not constitute additional hypothesis tests.

#### Multivariate Centroid Distances and Class-Associated Feature Attribution

For each prespecified contrast, group centroids were calculated as vectors of feature-wise means in the corresponding module’s common standardized feature space. Multivariate separation was quantified as the Euclidean distance between group centroids using 18 dimensions for Mouse-E and Macaque-M, ten dimensions for Mouse-M, and 19 dimensions for Macaque-E. Confidence intervals were obtained by recalculating group centroids and their Euclidean distances within each module-specific clustered bootstrap resample. Resamples lacking group for a given contrast were excluded from that contrast without imputation.

Class-associated feature attribution was evaluated using two complementary geometric measures while keeping frozen class labels unchanged: (1) the positive contribution of each feature to class-versus-complement separation and (2) the reduction in the class-mean one-versus-rest silhouette after excluding that feature. A feature was designated robustly class-associated only when both point estimates and their respective lower 95% clustered-bootstrap confidence bounds were greater than zero for both measures. These analyses provide post hoc descriptions of the geometry underlying the frozen classifications and do not establish causal effects or constitute independent biological validation.

#### Taxonomy Stability and Supervised Label Recoverability

Machine-learning analyses evaluated the recoverability and resampling stability of labels frozen before model fitting. Because predictors and labels were derived from the same phenotypic domain, supervised classification measured internal label recovery rather than independent biological validation. The prediction unit was the cell, whereas recording day and donor served as grouping units for mouse and macaque analyses, respectively. For each held-outfit, all data-adaptive preprocessing steps, including feature transformation, scaling, PCA, feature ranking, and classifier fitting, were restricted to the training partition, with fitted parameters applied unchanged to held-out cells. Repeated predictions of the same cell were aggregated and were not treated as independent biological replicates. Balanced accuracy was defined as the unweighted mean of class-specific recalls, and macro-F1 as the unweighted mean of class-specific F1 scores.

##### Mouse-E

Supervised validation used 450 GC-HC consensus cells from 160 recording days. Seven classifiers (Extra Trees, k-nearest neighbors, radial-basis-function [RBF] and linear support-vector machines, multinomial logistic regression, random forest, and histogram gradient boosting) were compared across 200 recording-day-grouped 75:25 training/test splits, keeping all cells from each recording day within the same partition. Within each split, minimum shifting, column-sum normalization to 10,000, log(1+x) transformation, Z-scoring, and three-component PCA were refitted using training cells only. The selected RBF-SVM confusion matrix pooled repeated held-out predictions and was normalized within frozen class; entries therefore represent prediction frequencies rather than 450 independent test observations. One-versus-rest ROC and precision-recall curves were calculated using each cell’s aggregated held-out class probabilities. As a negative control, labels were permuted in recording-day blocks 100 times, with each permutation evaluated using five fixed grouped splits. Empirical P values were calculated using a plus-one correction.

This 200-split validation analysis was distinct from the separate NPC4 repeated grouped five-fold sensitivity analysis. Mouse-E taxonomy stability was assessed independently of supervised prediction. Ward clustering was evaluated across two to ten PCs and two to eight clusters using adjusted Rand index (ARI) relative to the frozen E labels. Two hundred recording-day resamples compared Ward, k-means, Gaussian-mixture, and spectral clustering solutions, with additional comparisons using full-data assignments. For each cell, the consensus margin was defined as its mean co-clustering probability with cells of its own frozen class minus the greatest mean co-clustering probability with cells of another class.

Associations between E class and T identity or sequencing-submission batch were quantified using bias-corrected Cramer’s V and 1,000 recording-day-block permutations. Held-out permutation importance was calculated as the decrease in balanced accuracy following permutation of an individual feature in the test partition, using eight permutations per feature across 50 grouped splits. Extra Trees mean-decrease-in-impurity (MDI) importance was summarized across 50 training fits, and feature rankings were compared with absolute multinomial-logistic-regression coefficients using Spearman correlation. Progressive feature ablation ranked features within each training partition and evaluated reduced feature sets across 50 grouped splits. The feature-importance and t-SNE ablation displays included 18, 16, 13, and three retained features; t-SNE embeddings were descriptively refitted for each feature subset and were not measures of held-out classification performance.

##### Mouse-M

Supervised validation used all 187 cells with frozen M1–M4 assignments. Seven classifiers were compared across 500 valid recording-day-grouped 75:25 splits, requiring all four classes to be represented in both training and test partitions. The selected class-weighted RBF-SVM used training-fold preprocessing and three-component PCA. The row-normalized confusion matrix pooled repeated held-out predictions, whereas one-versus-rest ROC and precision-recall curves used each cell’s mean held-out class probabilities. Five hundred label permutations provided the negative-control balanced-accuracy distribution.

Unsupervised stability was evaluated by scanning two to ten PCs and two to eight clusters for Ward clustering. In a separate analysis, 500 resamples retaining approximately 80% of recording-day groups were used to refit transformations, scaling, and PCA before comparing Ward, k-means, Gaussian-mixture, and spectral clustering at three PCs and four groups. Cell-level co-clustering margins were calculated using the within-class versus highest between-class probability difference defined above. Associations with T identity and sequencing-submission batch were assessed using Cramer’s V and structured permutations.

Held-out feature permutation importance and Extra Trees MDI were evaluated separately. Feature-ranking agreement between Extra Trees and absolute multinomial-logistic-regression coefficients was assessed using Spearman correlation. Progressive feature ablation ranked features within training partitions and evaluated four subsets (all ten features, all but the leading two, all but the leading five, and the three lowest-ranked features) across the 500 grouped splits.

##### Macaque-E

Supervised validation used 368 GC-HC consensus cells, whereas de novo clustering analyses used all 390 complete cases. Seven classifiers were evaluated across 500 donor-grouped splits, each holding out 25% of donors and preventing donor overlap between training and test partitions. Extra Trees was selected for the displayed row-normalized pooled held-out confusion matrix. Each cell’s averaged held-out class probabilities were used for one-versus-rest ROC and precision-recall analyses. For the matched negative control, E labels were permuted within donors, and 500 null scores were obtained using fivefold donor-grouped validation. The observed score was calculated using the same fivefold validation scheme rather than the median of the separate 500-split analysis.

Unsupervised sensitivity was assessed using ARI across PC and cluster-number settings. Discovery recovery was evaluated by comparing clustering algorithms across 500 resamples retaining 80% of donors, followed by full-data agreement and cell-level co-clustering margin analyses. Associations with donor, T identity, and anatomical region were quantified using bias-corrected Cramer’s V and 5,000 structured permutations.

Held-out permutation importance was evaluated across 25 donor-grouped folds, whereas Extra Trees MDI stability was assessed across 500 splits. Feature-ranking agreement with logistic regression was evaluated using Spearman correlation. Progressive feature ablation ranked features independently within each of the 25 outer training folds.

##### Macaque-M

Supervised validation used 117 GC-HC consensus cells from 41 donors and the 18 frozen morphological features. Seven classifiers were evaluated using the same 500 valid donor-grouped 75:25 splits, requiring all four classes in both training and test partitions. Adaptive transformations, Z-scoring, and five-component PCA were fitted separately within each training partition. The selected class-weighted RBF-SVM provided pooled held-out class recalls and averaged cell-level probabilities for one-versus-rest ROC and precision-recall analyses. The matched negative control comprised 500 within-donor label permutations evaluated using the same donor splits. Empirical P values were calculated as (b+1)/501, where b represents the number of null scores at least as large as the observed score.

De novo stability was evaluated by scanning two to ten PCs and two to eight clusters for Ward clustering across 500 resamples retaining approximately 80% of donors. Ward, k-means, Gaussian-mixture, and spectral clustering were compared using five PCs and four groups, with cell-level co-clustering margins calculated using the same within-class versus highest between-class definition. Associations with donor, anatomical region, T identity, and available E-class annotations were assessed using Cramer’s V and 500 structured permutations; E-class analyses were restricted to cells with available annotations.

For feature attribution, each outer training set was further subdivided by donor for inner held-out permutation importance, using five permutations per feature. Extra Trees MDI was calculated from transformed features without PCA across the 500 outer training sets. Feature rankings were compared with absolute standardized multinomial-logistic-regression coefficients using Spearman correlation. Nested feature ablation ranked features by Extra Trees MDI within each outer training set and compared four subsets (all 18 features, all but the leading two, all but the leading five, and the three lowest-ranked features) in held-out donors.

#### Quantification and Statistical Analysis

Unless otherwise specified, sample sizes refer to cells; donor and recording-day sample sizes are reported explicitly. All statistical tests were two-sided. Multiple-testing correction was performed within the prespecified feature or contrast families described above. Bootstrap confidence intervals were calculated using the percentile method (2.5th and 97.5th percentiles). No hypothesis-testing procedure was used to define the frozen electrophysiological (E) or morphological (M) classes. Random seeds, cell-level assignments, complete feature orders, transformation parameters, derived statistics, and software environments are documented in the frozen module manifests and source-data packages.

#### Software and Numerical Reproducibility

All macaque transcriptome-to-electrophysiology RRR analyses were performed using Python 3.14.3, NumPy 2.4.6, pandas 2.3.3, SciPy 1.17.1, scikit-learn 1.8.0, h5py 3.16.0, and Matplotlib 3.10.9. Recalculation from the processed expression matrix reproduced the archived cell scores and loading coefficients to floating-point precision.

Macaque transcriptome-to-morphology RRR was performed using Python 3.14.3 with NumPy 2.4.6, pandas 2.3.3, SciPy 1.17.1, scikit-learn 1.8.0, Matplotlib 3.10.9, and h5py 3.16.0. This statement applies specifically to reduced-rank regression; hierarchical clustering, graph clustering, and portions of figure generation also used R and are documented in the corresponding finalized analysis records.

Final mouse electrophysiology analyses were performed using R 4.5.1 and Python 3.14.3 under Windows 11. The archived environment records include exact package versions, executable analysis scripts, finalized inputs, output tables, and SHA-256 checksums; all 24 prespecified concordance checks were passed.

The mouse transcriptome-to-morphology RRR analysis was performed using Python 3.14.3, NumPy 2.4.6, pandas 2.3.3, SciPy 1.17.1, scikit-learn 1.8.0, and Matplotlib 3.10.9. A clean rerun of the strict n = 168 RRR reproduced the archived cell order exactly and reproduced transcriptomic scores, morphology scores, and loading coefficients with maximum absolute numerical differences below 1.8 × 10⁻¹³.

#### Supplementary Reproducibility Parameters

The following finalized parameters summarize the class-discovery settings used in the four phenotypic datasets. Random seeds not listed here are documented in the corresponding finalized reproducibility records and will be reported with the final public code release.

| **Dataset** | **PCs** | **HC** | **GC resolution** | **Raw GC** | **Final K** | **GC mapping** | **Known seed** |
|---|---|---|---|---|---|---|---|
| macaque E | 3 | Ward.D2 | 3.0 | 15 | 4 | surjective maximum overlap | 777 |
| macaque M | 5 | Ward.D2 | 2.3 | 13 | 4 | maximum overlap | 777 |
| mouse E | 3 | Ward.D2 | 1.5 | 11 | 5 | finalized 5-class mapping | 20260722 |
| mouse M | 3 | Ward.D2 | 0.50 | 4 | 4 | one-to-one | 20260825 |

## Data Availability

Processed macaque Patch-seq expression matrices and associated metadata were obtained from the Allen Brain Cell Atlas Human–Mammalian Brain Atlas basal ganglia macaque Patch-seq release, version 20260228 (HMBA-Macaque-PatchSeq-BG-log2.h5ad; CC BY-NC 4.0). The processed release aggregates data from multiple source records and should not be attributed to a single Dandiset. Raw sequencing data from the corresponding study are available via the NeMO Archive collection nemo:dat-nsm6mxv. Electrophysiological NWB data are distributed across the versioned DANDI records cited in the source study^72^. Mouse Patch-seq, electrophysiology, and morphology data were generated in the present study and should not be assigned the macaque HMBA, NeMO, or DANDI identifiers. Mouse RNA-seq data generated in this study have been deposited in the Gene Expression Omnibus under accession number GSE349393.

## Code Availability

Custom analysis code, finalized inputs, numerical results, parameter records, and reproducibility checks are available at https://github.com/wqsuab-code/PatchSeq-MSN-analysis.

---

**Figure S1.**
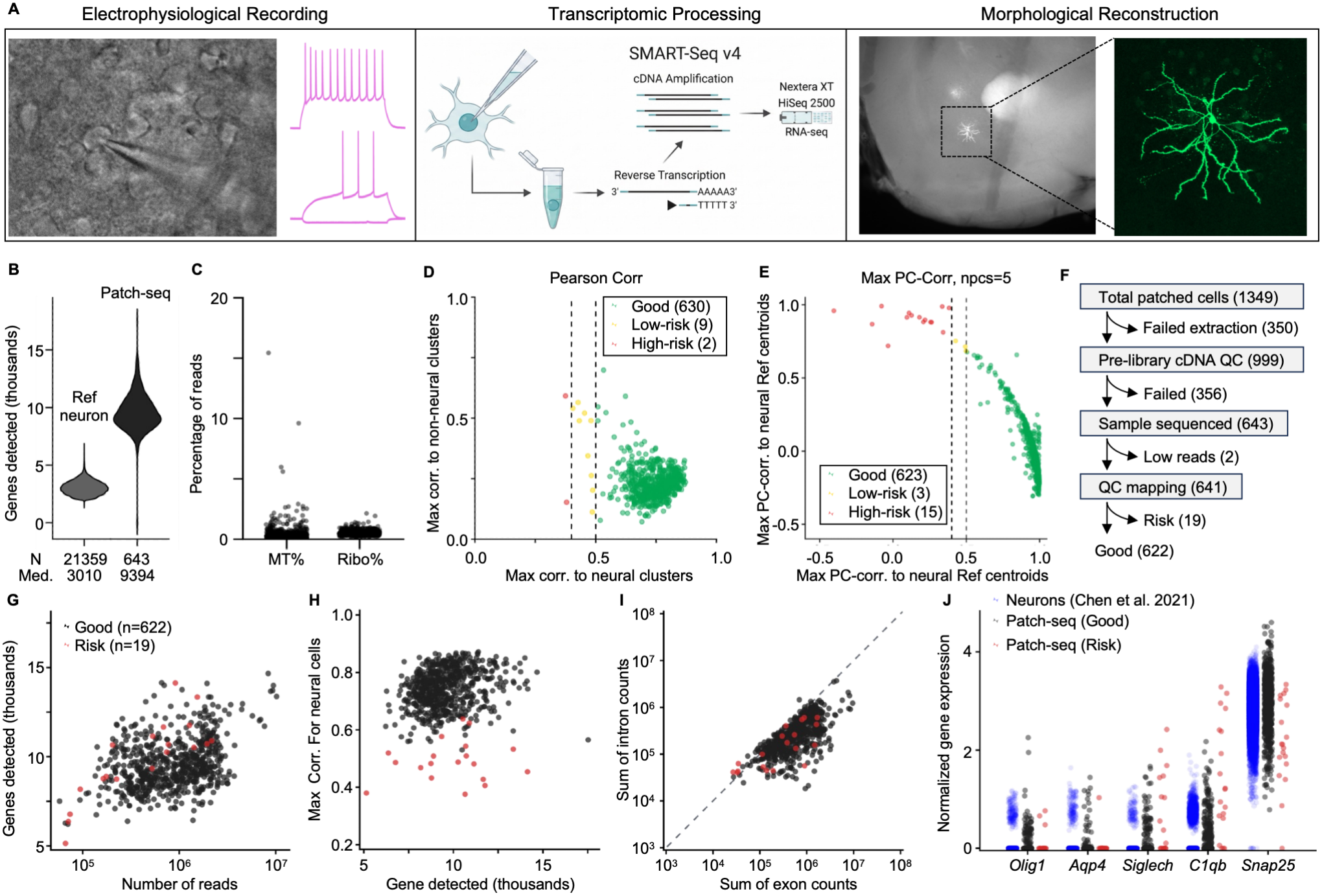
Patch-Seq Workflow and Transcriptomic Data Quality Control. Related to Figure 1. (A) Schematic of the Patch-seq workflow integrating whole-cell electrophysiological recording, Smart-seq4-based RNA sequencing, and biocytin staining from single neurons. (B) Violin plots comparing the total number of genes detected in reference dissociated neurons^46^ and Patch-seq profiled neurons; sample sizes (N) and medians (Med.) are indicated beneath each plot. (C) Proportion of mitochondrial (MT) and ribosomal (Ribo) transcripts detected in Patch-seq cells. (D) Transcriptomic quality control (QC) using Pearson correlation between each Patch-seq neuron (n = 641) and neural/non-neural reference centroids; plotted are maximum neural versus maximum non-neural centroid correlations. Dashed lines denote thresholds at 0.40 and 0.50. Cells classified as Good (R ≥ 0.50, n = 630), low risk (0.4 < R < 0.5, n = 9), or high risk (R ≤ 0.4, n = 2). (E) QC using correlations in five-principal-component (PC) space, yielding 623 Good, 3 low-risk, and 15 high-risk neurons. (F) Sample attrition and QC workflow: of 1,349 patched neurons, 350 failed content extraction and 356 failed pre-library cDNA QC; 643 libraries sequenced, 2 excluded for low read depth, yielding 641 cells for mapping. Consensus QC classified 622 Good and 19 Risk cells. (G) Number of genes detected versus total reads for Good and Risk neurons. (H) Maximum Pearson correlation with neural reference centroid versus number of detected genes. (I) Comparison of intron- and exon-aligned counts (dashed line = equality). (J) Log-normalized expression of non-neuronal markers (*Olig1*, *Aqp4*, *Siglech*, *C1qb*) and neuronal marker S*nap25* in reference neurons and Patch-seq neurons passing or failing QC; each point is one neuron.

**Figure S2.**
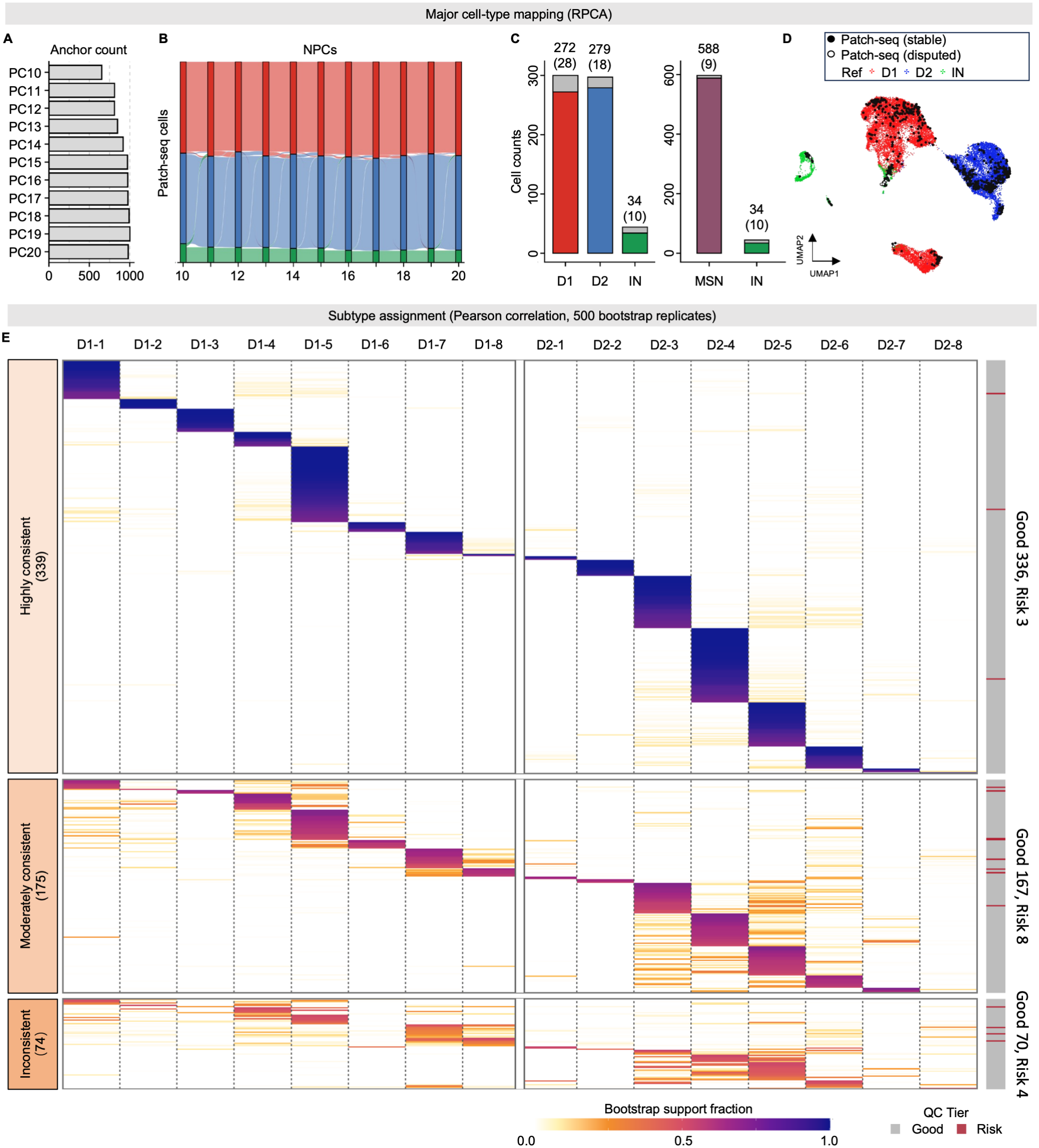
Stability of Major Cell-Type and MSN Subtype Assignments. Related to Figure 1. (A) Number of Robust Principal Component Analysis (RPCA) transfer anchors identified across principal component (PC) settings (10-20 PCs) for reference mapping; 654 to 1,003 anchors were identified. (B) Alluvial plot showing D1-MSN, D2-MSN, and interneuron assignments across RPCA dimensionality scans; ribbon width represents cell numbers. The 10-PC result serves as an exploratory boundary, with final stability assessed using 11-20 PCs. (C) Summary of fine- and root-level RPCA classifications. Colored bars indicate cells with invariant identities across PC settings (272 D1-MSNs, 279 D2-MSNs, 34 interneurons). At the root level, 588 cells were classified as stable MSNs and 34 as stable interneurons; grey bars indicate variable assignments. (D) Patch-seq neurons projected onto the reference neuronal Uniform Manifold Approximation and Projection (UMAP): reference D1-MSNs (red), D2-MSNs (blue), and interneurons (green). Solid black symbols mark stably identified MSNs or interneurons (n = 622); open symbols indicate cells with disputed identities (n = 19). (E) Stability of Pearson subtype assignments for 588 RPCA-stable MSNs. Each row is a Patch-seq neuron; columns represent 16 reference MSN subtypes, and tile color denotes the fraction of 500 gene-bootstrap replicates assigning each cell to each subtype. MSNs are grouped by consistency: highly consistent (n = 339), moderately consistent (n = 175), inconsistent (n = 74); classification criteria are in Methods. Right annotation indicates transcriptomic QC status. Bootstrap support measures sensitivity to feature resampling, not calibrated classification probability.

**Figure S3.**
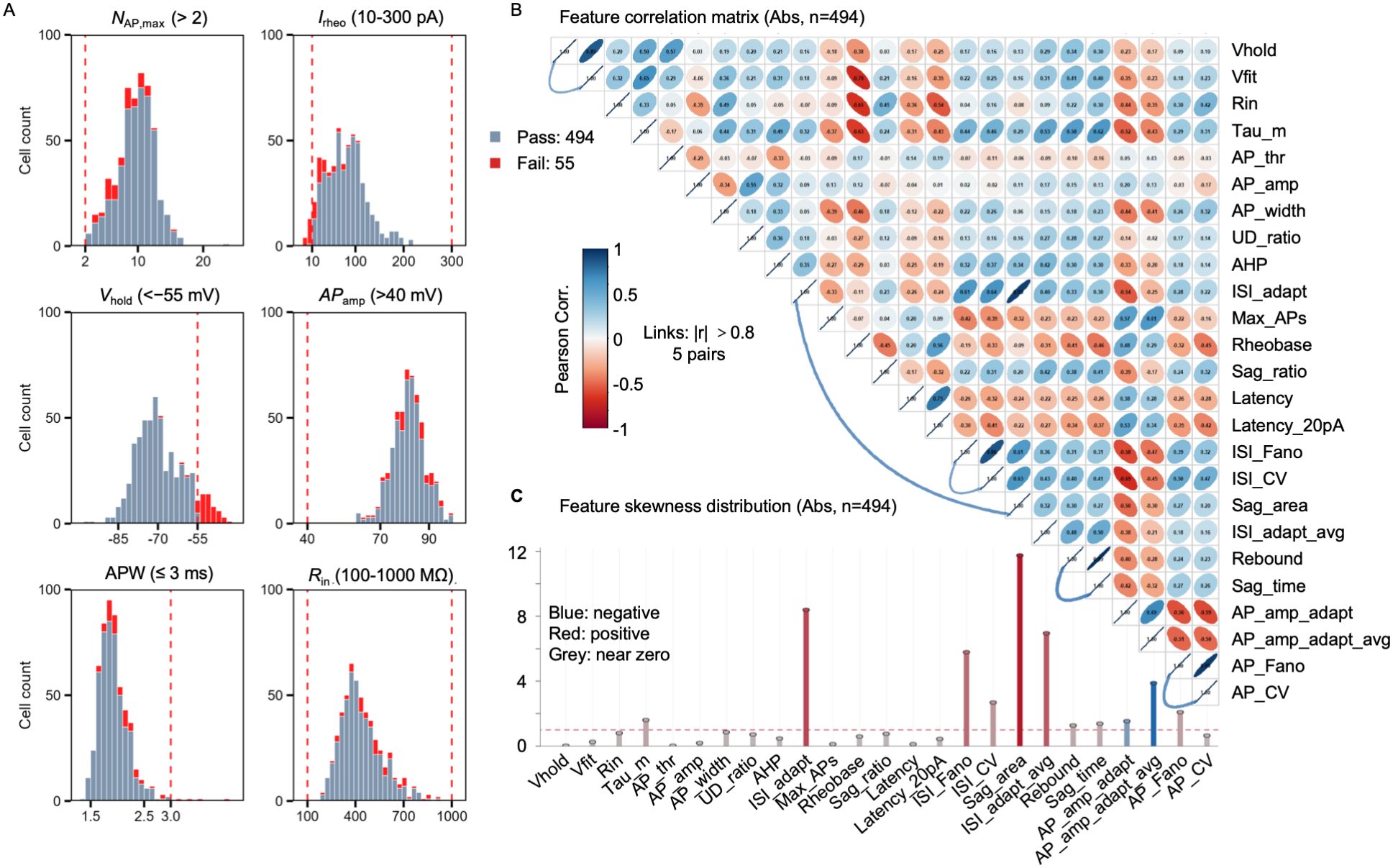
Electrophysiological Quality Control and Assessment of Feature Redundancy and Distributional Asymmetry. Related to Figure 2. (A) Distributions of six prespecified quality-control (QC) metrics across 549 nucleus accumbens (NAc) medium spiny neuron (MSN) recordings. Cells meeting all six QC criteria are shown in blue-gray (pass, n = 494), whereas cells failing at least one criterion, including those with missing QC measurements, are shown in red (fail, n = 55). Red dashed lines indicate the inclusion thresholds: maximum action-potential count (NAP,max > 2); rheobase current (10–300 pA); holding membrane potential (Vhold < −55 mV); action-potential amplitude (APamp > 40 mV); action-potential width (APW ≤ 3 ms); and input resistance (Rin = 100–1,000 MΩ). Bar heights indicate the number of cells in each histogram bin. (B) Upper-triangular matrix showing pairwise Pearson correlations among 25 electrophysiological features in the 494 QC-passing cells. Values within the ellipses indicate Pearson’s correlation coefficient (r), calculated using pairwise-complete observations. Ellipse color indicates the direction of association (blue, positive; red, negative), whereas ellipse elongation reflects correlation magnitude. Curved links highlight the five feature pairs with absolute correlation coefficients greater than 0.8, identifying strongly correlated measurements considered during feature selection. (C) Distributional asymmetry of the same 25 electrophysiological features in the QC-passing cohort. Skewness was calculated as the standardized third central moment. Stem height represents absolute skewness, whereas color indicates its direction (blue, negative; red, positive; gray, near zero). The horizontal dashed line indicates an absolute skewness of 1, used as a descriptive threshold for strongly asymmetric distributions. No inferential statistical tests were performed in (B) or (C); these analyses were used to assess feature collinearity and guide subsequent feature transformation and selection. Here and throughout, n denotes the number of individual cells. Abbreviations: AHP, afterhyperpolarization; AP, action potential; APW, action-potential width; CV, coefficient of variation; ISI, interspike interval; Rin, input resistance; Tau_m, membrane time constant; Vfit, fitted membrane potential; Vhold, holding membrane potential.

**Figure S4.**
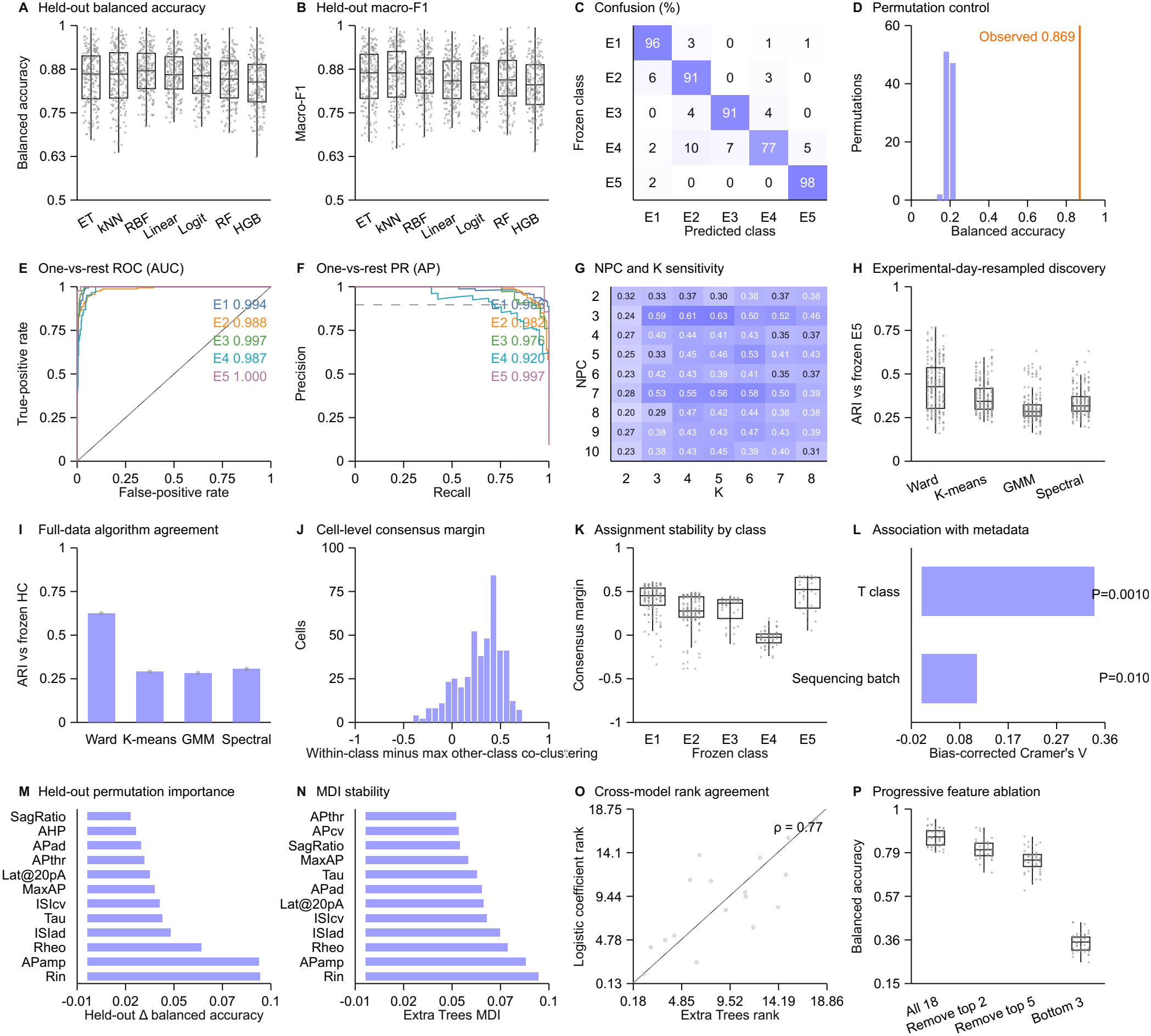
Machine-Learning and Resampling Analyses Support the Robustness of Five Consensus Electrophysiological Clusters. Related to Figure 2. (A and B) Held-out balanced accuracy (A) and macro-F1 (B) for seven classifiers across 200 recording-day-grouped 75:25 train–test splits. Cells from each recording day were assigned exclusively to either set. Points represent individual splits; boxes show medians and interquartile ranges (IQRs), with whiskers extending to 1.5 × IQR. ET, Extra Trees; kNN, k-nearest neighbors; RBF, radial-basis-function support vector machine; Linear, linear support vector machine; Logit, multinomial logistic regression; RF, random forest; HGB, histogram gradient boosting. (C) Row-normalized confusion matrix of aggregated held-out RBF-SVM predictions. Rows indicate frozen HC–GC consensus classes and columns indicate predicted classes. Values represent percentages within each reference class. Overall accuracy was 91.3% (411/450), with E1–E5 recall values of 95.8%, 91.3%, 91.1%, 77.0%, and 97.6%, respectively. (D) Recording-day-block permutation control. The purple histogram shows mean held-out balanced accuracy across 100 structured label permutations, each evaluated using five fixed recording-day-grouped splits. The orange line indicates observed balanced accuracy (0.869), exceeding all permuted values (0.155–0.233; empirical *P* = 0.0099). (E and F) One-versus-rest receiver operating characteristic (ROC; E) and precision–recall (F) curves based on aggregated held-out RBF-SVM probabilities. ROC-AUC values for E1–E5 were 0.994, 0.988, 0.997, 0.987, and 1.000; corresponding average precision values were 0.986, 0.982, 0.976, 0.920, and 0.997. Colors denote E1 (blue), E2 (orange), E3 (green), E4 (cyan), and E5 (purple). (G) Sensitivity of Ward clustering to the number of principal components (NPC, 2–10) and clusters (K, 2–8). Cells show adjusted Rand index (ARI) relative to frozen E1–E5 labels. The maximum ARI occurred at NPC = 3 and K = 5. (H) Recovery of the frozen E-class structure across 200 recording-day resamples using Ward, k-means, Gaussian mixture, and spectral clustering. Points represent individual fits; boxes show medians and IQRs. (I) Agreement between full-dataset unsupervised clustering and the frozen E1–E5 partition. ARI values were 0.625 for Ward, 0.290 for k-means, 0.283 for Gaussian mixture, and 0.306 for spectral clustering. (J and K) Cell-level consensus margins from 200 recording-day-resampled Ward-clustering analyses, defined as the mean within-class co-clustering probability minus the highest mean probability of co-clustering with another class. Positive values indicate preferential reassociation with the frozen class. Overall and class-stratified distributions are shown in (J) and (K), respectively. Median margins for E1–E5 were 0.45, 0.28, 0.37, −0.03, and 0.51, respectively. (L) Associations between frozen E class and metadata, quantified using bias-corrected Cramér’s V and assessed by 1,000 recording-day-block permutations. T identity showed a moderate association (V = 0.341, n = 438, *P* = 0.0010), whereas sequencing-submission batch showed a weaker association (V = 0.109, n = 450, *P* = 0.0100). (M) Held-out permutation importance across 50 recording-day-grouped splits. Each feature was independently permuted eight times in the test set; importance represents the resulting decrease in balanced accuracy. Bars show mean importance for the 12 highest-ranked features. (N) Extra Trees mean decrease in impurity (MDI) importance across 50 training-set fits. Bars show median importance for the 12 highest-ranked features. (O) Agreement between Extra Trees importance and absolute multinomial logistic-regression coefficient rankings. Each point represents one feature; the dashed line indicates identical rankings (Spearman’s ρ = 0.767). (P) Progressive feature ablation across 50 recording-day-grouped splits. Feature subsets were defined within each training set and evaluated in the corresponding held-out cells. Median balanced accuracy decreased from 0.86 with all 18 features to 0.80 after removing the top two, 0.75 after removing the top five, and 0.34 with only the three lowest-ranked features.

**Figure S5.**
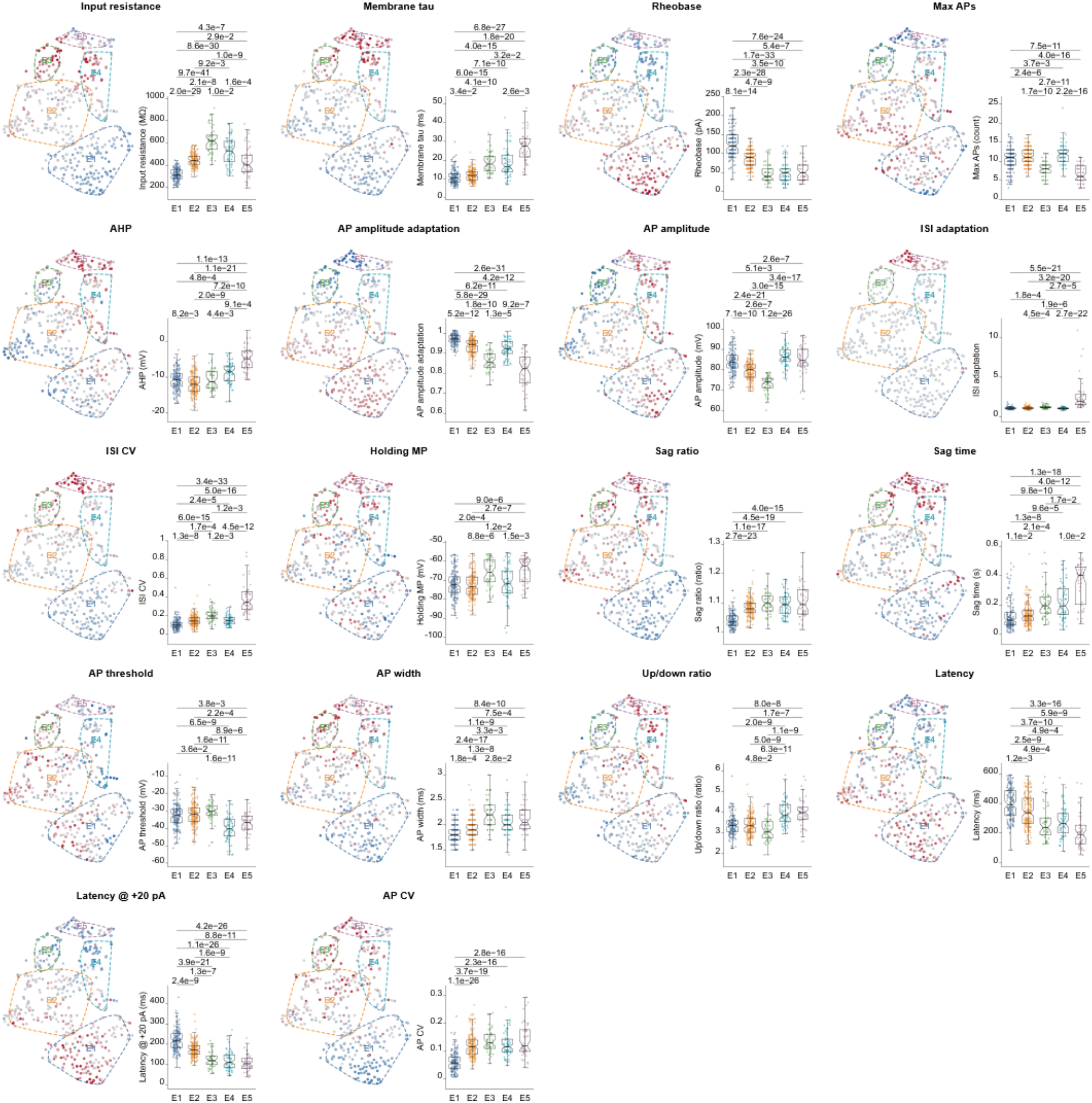
Electrophysiological Features Distinguish Five Consensus E-Types of Mouse MSNs. Related to Figure 2. For each of 18 electrophysiological features, the left panel shows the same fixed t-SNE embedding of 450 HC–GC consensus cells, colored by the corresponding frozen feature Z score; t-SNE coordinates were not recomputed for individual features. Colors were clipped at Z = −2.5 and +2.5 for visualization only. Dashed outlines indicate the frozen E-class regions, and labels identify E1–E5. The right panel shows the corresponding measurements on their original scales for E1 (n = 142), E2 (n = 160), E3 (n = 45), E4 (n = 61), and E5 (n = 42). Points represent individual cells and are colored by E class. Boxes span the 25^th^–75^th^ percentiles, center lines indicate medians, notches approximate 95% confidence intervals for the median, and whiskers extend to the most extreme observations within 1.5 times the interquartile range. Overall differences among E classes were assessed separately for each feature using two-sided Kruskal–Wallis tests; omnibus *P* values were adjusted across the 18 features using the Benjamini–Hochberg procedure. Pairwise comparisons were performed using two-sided Dunn tests with Holm correction across the ten E-class contrasts within each feature. Values above the brackets are Holm-adjusted *P* values; only adjusted *P* < 0.05 is displayed. Statistical analyses treated individual cells as observations. Abbreviations: AP, action potential; AHP, afterhyperpolarization; CV, coefficient of variation; HC, hierarchical clustering; GC, graph-based clustering; ISI, interspike interval; MP, membrane potential.

**Figure S6.**
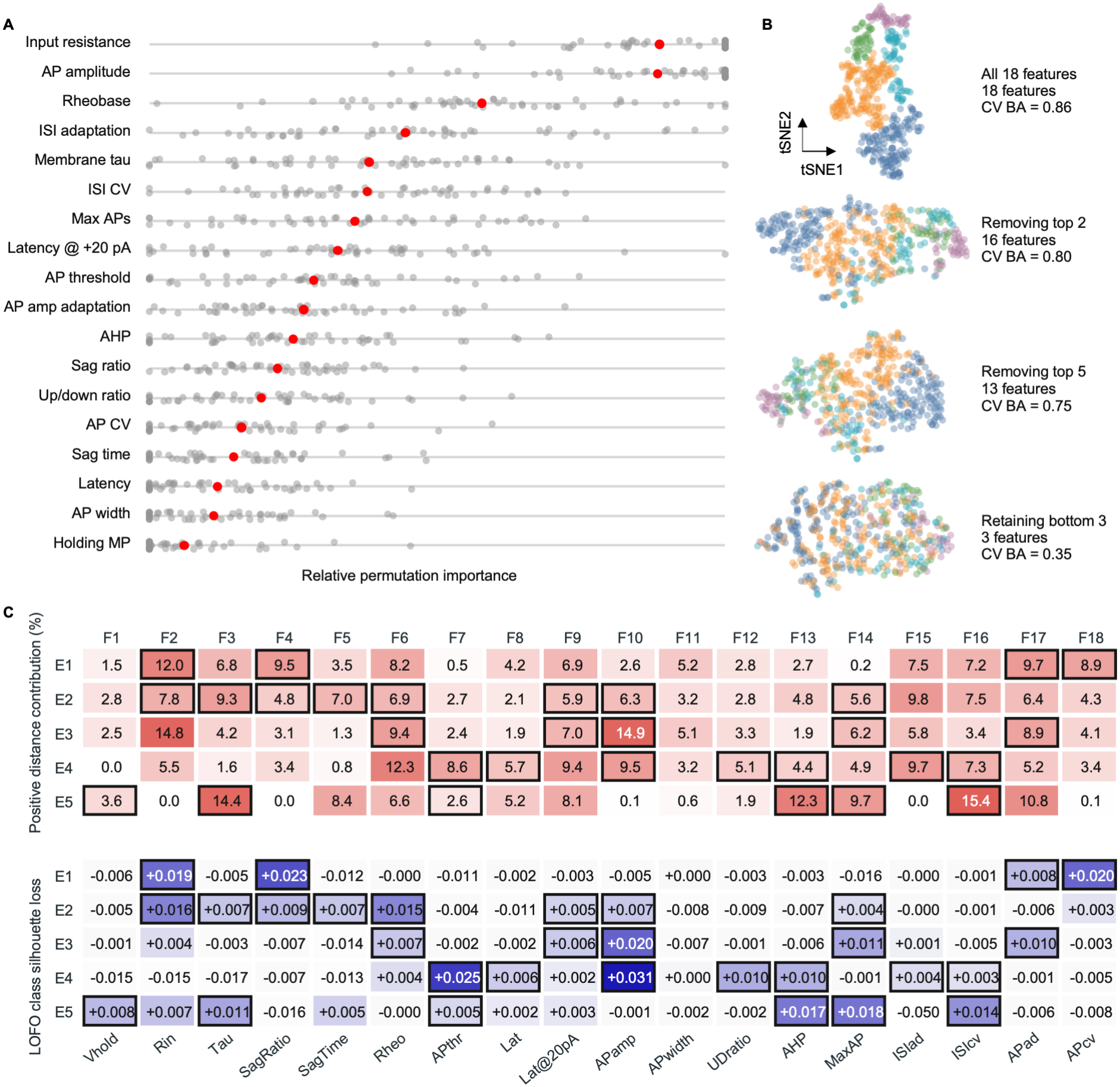
Distributed and Class-Specific Electrophysiological Features Support the Five-Consensus E-Clusters. Related to Figure 2. (A) Held-out permutation importance of 18 electrophysiological features for predicting frozen E1–E5 consensus labels in 450 GC–HC consensus cells. Across 50 recording-day-grouped 75:25 train–test splits, preprocessing and a class-weighted Extra Trees classifier were fitted exclusively on training cells. Feature importance was quantified as the decrease in held-out balanced accuracy after feature permutation. Negative values were set to zero, and positive values were normalized to the maximum within each split. Gray symbols and lines represent individual splits; red symbols indicate mean relative importance. Features are ordered by decreasing mean importance. (B) t-SNE visualizations of the same 450 cells using all 18 features, after removal of the two or five highest-ranked features or using only the three lowest-ranked features. The full-feature panel shows frozen GC t-SNE coordinates; reduced-feature embeddings were independently refitted for visualization. Mean recording-day-grouped held-out balanced accuracy was 0.86, 0.80, 0.75, and 0.35, respectively. Cells are colored by frozen consensus class: E1 (blue), E2 (orange), E3 (green), E4 (cyan), and E5 (mauve). (C) Class-specific contributions of 18 electrophysiological features in 441 GC–HC consensus cells (E1–E5: n = 140, 155, 45, 59, and 42; 158 recording days). Rows represent frozen E classes, and columns represent features F1–F18. The upper heatmap shows positive feature contributions to the difference between mean squared between-class and within-class distances, normalized to sum to 100% within each cluster. The lower heatmap shows class-mean leave-one-feature-out (LOFO) silhouette loss, calculated as the full-space silhouette value minus that after feature removal; positive values indicate reduced class separation. Values are point estimates. Black outlines indicate associations for which both measures were positive and their lower 95% confidence limits exceeded zero. Confidence intervals were estimated from 5,000 recording-day-grouped bootstrap replicates. E-class labels and frozen feature Z scores were held constant throughout the analysis. F1–F18 correspond to Vhold, holding membrane potential; Rin, input resistance; Tau, membrane time constant; SagRatio, sag ratio; SagTime, sag time; Rheo, rheobase; APthr, action-potential threshold; Lat, latency; Lat@20pA, latency at 20 pA above rheobase; APamp, action-potential amplitude; APwidth, action-potential width; UDratio, upstroke-to-downstroke ratio; AHP, afterhyperpolarization; MaxAP, maximum number of action potentials; ISIad, interspike-interval adaptation; ISIcv, interspike-interval coefficient of variation; APad, action-potential amplitude adaptation; and APcv, action-potential coefficient of variation. BA, balanced accuracy; LOFO, leave-one-feature-out; t-SNE, t-distributed stochastic neighbor embedding.

**Figure S7.**
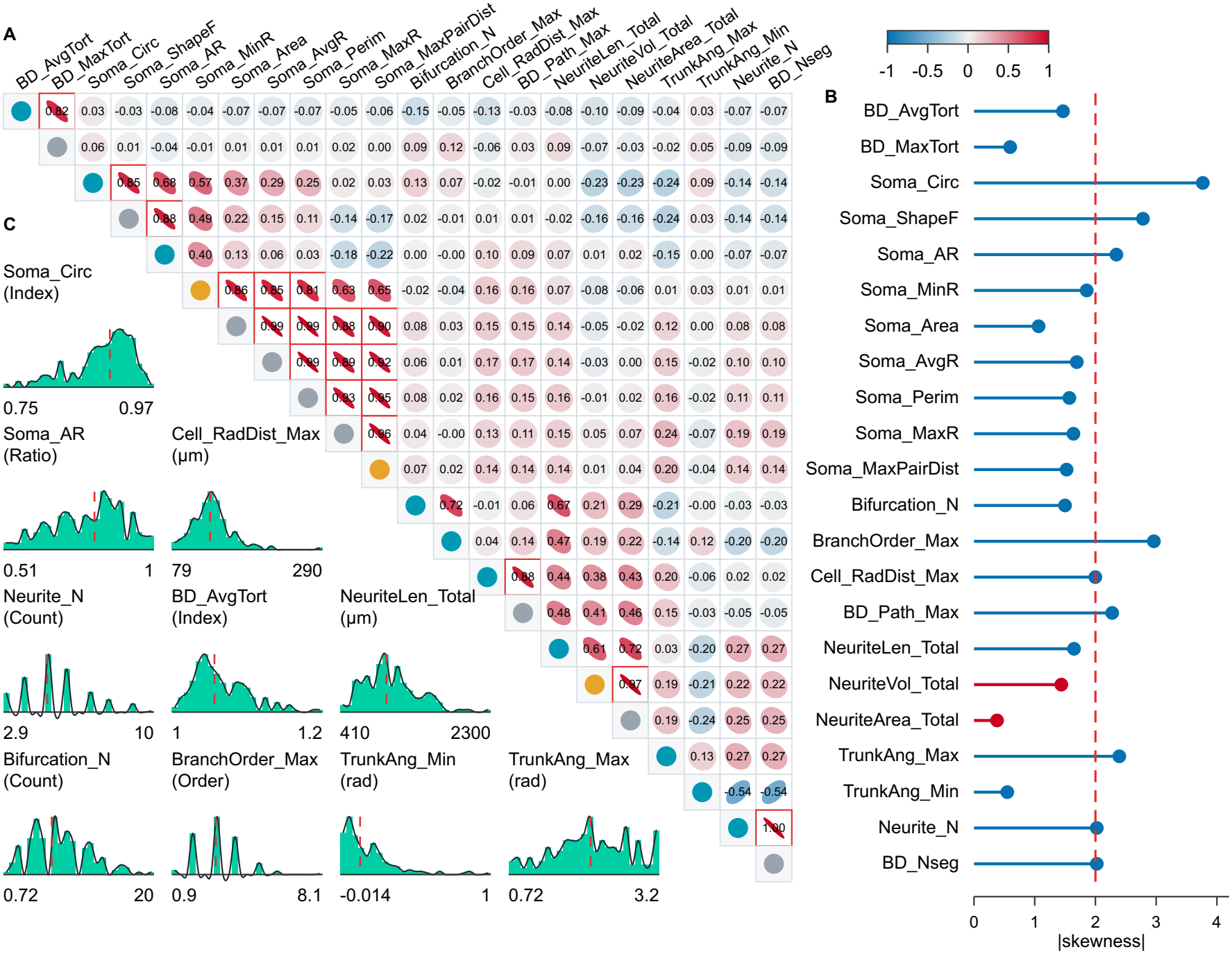
Selection and Distribution of Morphological Features of Mouse MSNs. Related to Figure 4. (A) Pairwise Spearman correlations among 22 candidate morphological features measured in 187 cells, calculated using log1p-transformed values. Numbers indicate Spearman’s correlation coefficients (ρ). Red outlines highlight the 19 feature pairs with |ρ| ≥ 0.80. Diagonal symbols indicate the final ten selected features (teal), three additional features retained after redundancy filtering (orange), and nine features excluded as redundant (gray). (B) Absolute skewness of the 22 candidate features after transformation. Colors indicate the direction of skewness (blue, negative; red, positive). The dashed line indicates an absolute skewness of 2. (C) Distributions of the original values for the final ten selected features, shown as 20-bin histograms. Black lines connect histogram bin heights, and red dashed lines indicate medians. The three features retained after redundancy filtering but not included in the final feature set were soma minimal radius, soma maximum pairwise distance, and total neurite volume.

**Figure S8.**
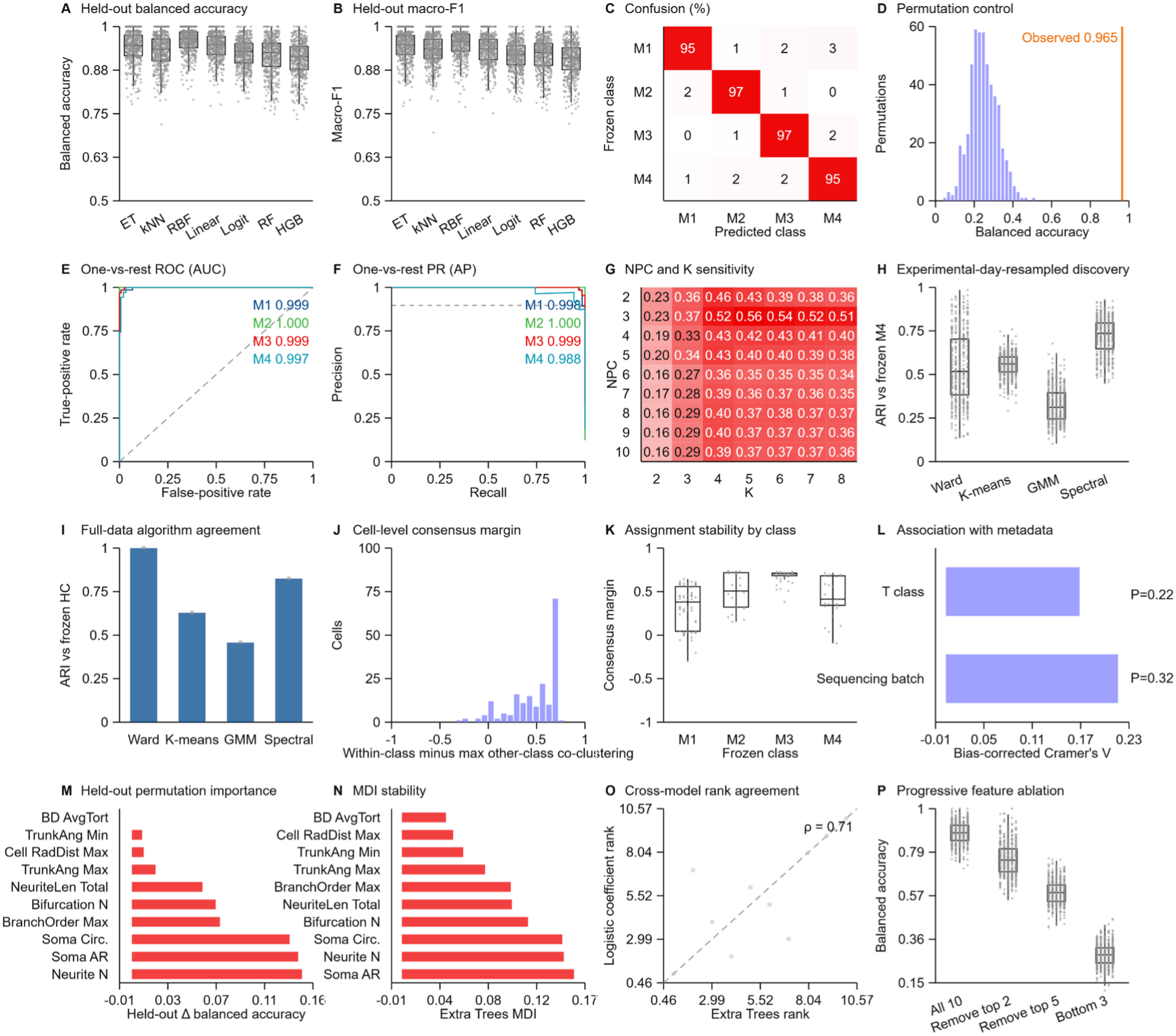
Internal Validation of Four Mouse MSN Morphological Classes. Related to Figure 4. (A and B) Held-out balanced accuracy (BA) and macro-F1 scores for seven classifiers across 500 recording-day-grouped 75:25 train–test splits. Boxes show medians and IQRs; whiskers extend to 1.5 × IQR. The class-weighted RBF SVM achieved median BA of 0.965 (95% interval, 0.873–1.000) and macro-F1 of 0.957 (0.861–1.000). (C) Row-normalized confusion matrix from pooled held-out RBF SVM predictions, with classification rates of 95%, 97%, 97%, and 95% for M1–M4. (D) Recording-day-grouped permutation control (500 label permutations). Observed median BA was 0.965 versus a permutation median of 0.247 (empirical *P* = 0.002). (E and F) One-versus-rest ROC and precision–recall curves based on mean held-out class probabilities. ROC-AUC values for M1–M4 were 0.999, 1.000, 0.999, and 0.997; average precision values were 0.998, 1.000, 0.999, and 0.988. (G and H) Unsupervised recovery of frozen morphological classes across 500 recording-day-grouped resamples. (G) Median ARI for Ward clustering across 2–10 PCs and 2–8 clusters. (H) ARI distributions for four algorithms at NPC = 3 and K = 4. (I) Agreement between full-data clustering and frozen hierarchical-clustering labels; Ward agreement was 1.0 by construction. (J and K) Cell-level co-clustering stability for Ward clustering at NPC = 3 and K = 4. Nine cells had consensus margins ≤ 0, and 22 had margins < 0.10. (L) Associations of M class with T class and sequencing-submission batch (Cramér’s V = 0.170 and 0.219; permutation *P* = 0.22 and 0.32, respectively). (M and N) Feature importance from held-out permutation analysis (M) and Extra Trees mean decrease in impurity (MDI; N). (O) Agreement between Extra Trees MDI and absolute logistic regression coefficient rankings (Spearman’s ρ = 0.71, *P* = 0.022). (P) Progressive feature ablation across 500 grouped splits. Median BA was 0.883 with all ten features, 0.749 after removing the two highest-ranked features, 0.590 after removing five, and 0.287 with only the three lowest-ranked features.

**Figure S9.**
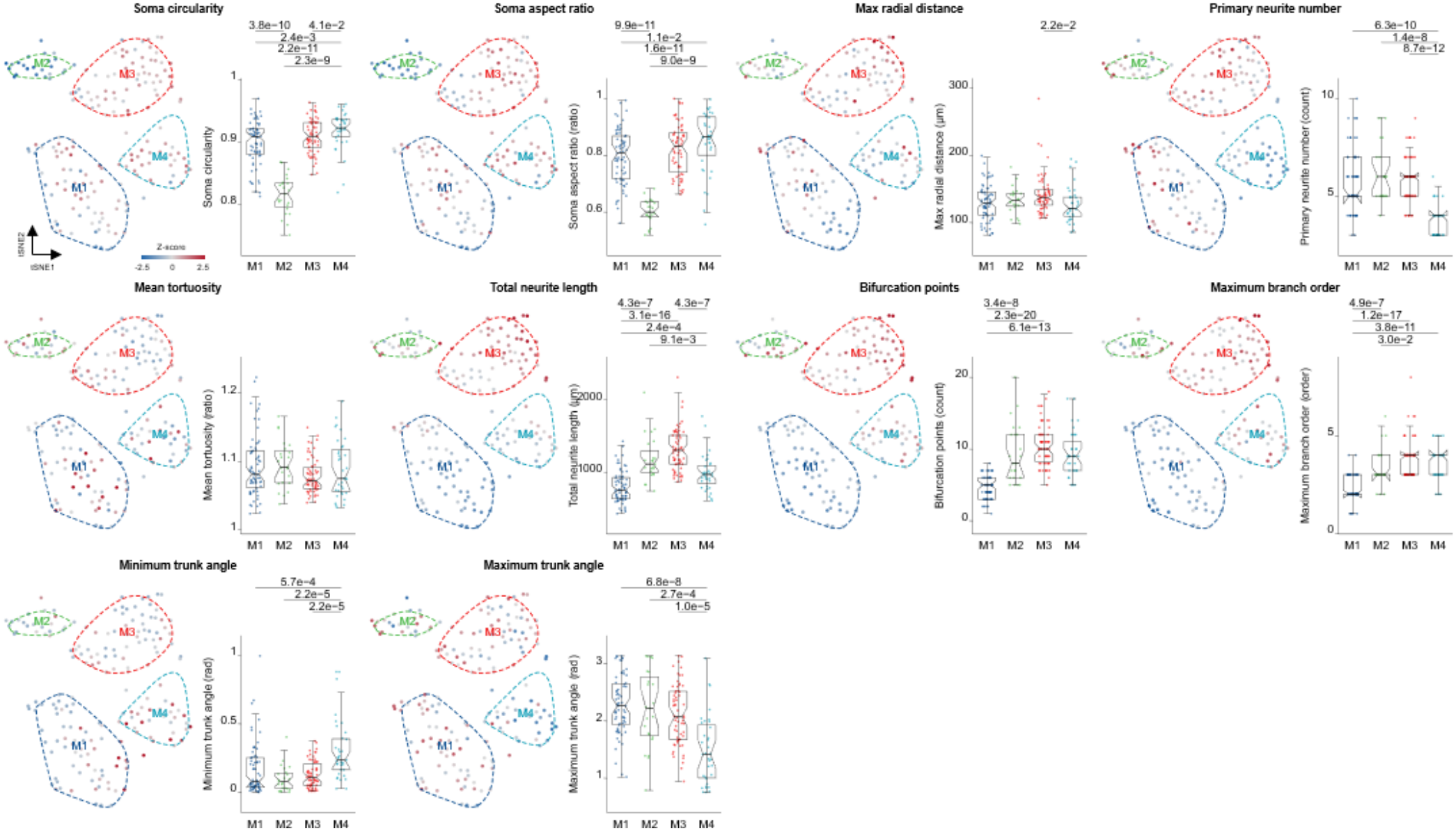
Morphological Feature Differences Among Four Mouse MSN Morphological Classes. Related to Figure 4. Distributions and t-SNE visualizations of ten features defining four morphological classes (M1–M4; n = 187 neurons). Features were selected from 22 candidates based on redundancy, distribution, and measurement reliability. Left, t-SNE plots colored by feature Z-scores, with dashed contours marking the central 95% of each class. Right, raw feature values by class, shown as notched box plots. Pairwise comparisons used two-sided Mann–Whitney U tests with Benjamini–Hochberg correction (*P* < 0.05). Mean tortuosity did not differ significantly among classes. All cells had complete feature data.

**Figure S10.**
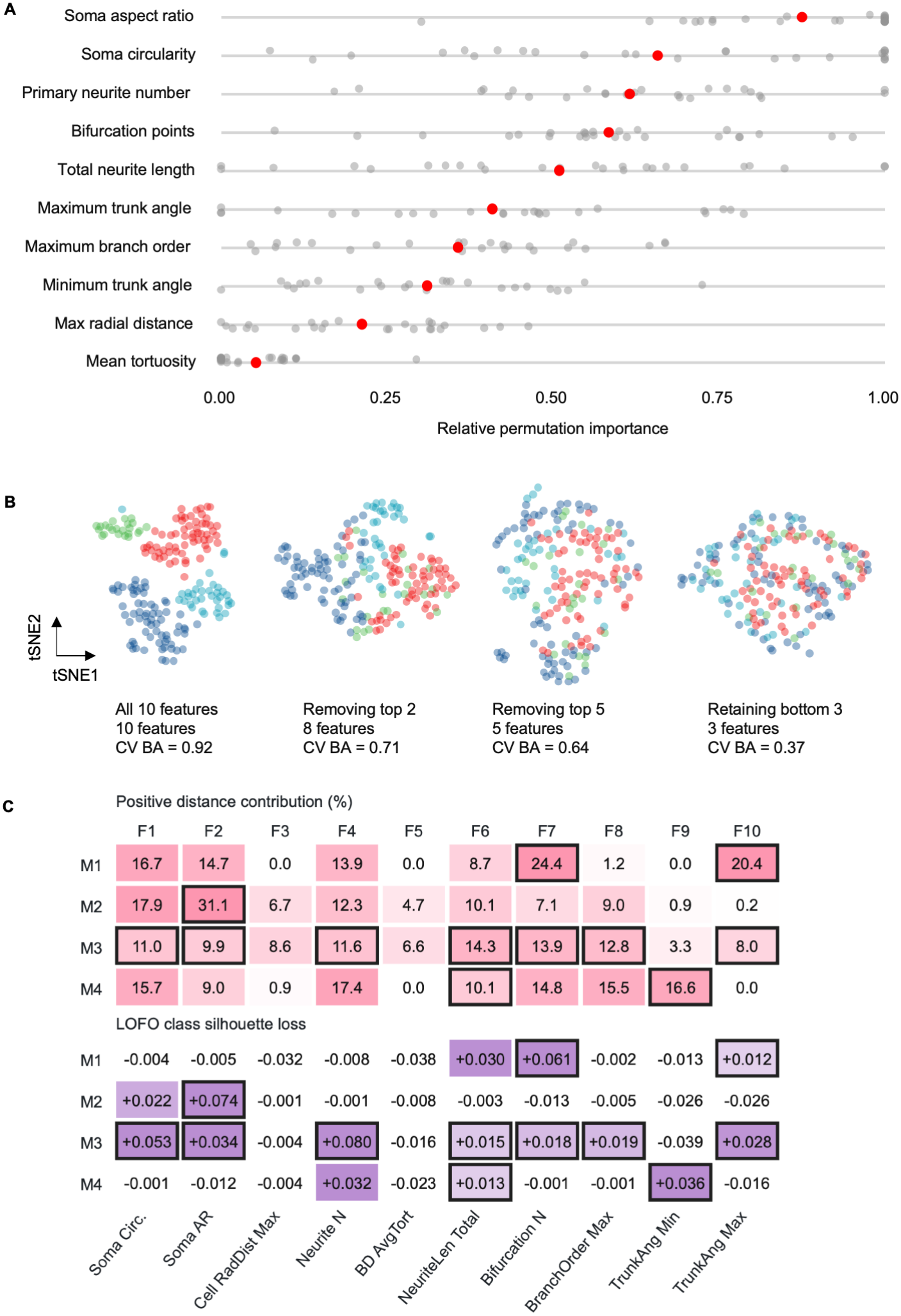
Feature Contributions to Mouse MSN Morphological Classes. Related to Figure 4. (A) Held-out permutation importance of ten morphological features across 25 recording-day-grouped outer folds, quantified as the decrease in balanced accuracy (BA) after feature permutation. Gray and red points indicate individual-fold and mean importance, respectively. (B) t-SNE embeddings before and after progressive feature removal. The all-feature embedding uses the frozen first three principal components (PCs); reduced-feature embeddings were independently refitted and are not coordinate-matched. Cells are colored by M class. Mean held-out BA across 25 folds was 0.92, 0.71, 0.64, and 0.37 for all ten, eight, five, and three retained features, respectively. (C) Class-specific feature attribution using the frozen ten-feature Z-score matrix. Upper and lower heatmaps show normalized contributions to between-versus-within class separation and changes in mean silhouette after feature removal, respectively. Positive values indicate contributions to class separation. Black outlines identify features with positive estimates and lower 95% bootstrap confidence limits above zero for both measures (5,000 recording-day-grouped resamples). F1–F10 represent soma circularity, soma aspect ratio, maximum cell radial distance, neurite number, basal dendrite average tortuosity, total neurite length, bifurcation number, maximum branch order, minimum trunk angle, and maximum trunk angle, respectively.

**Figure S11.**
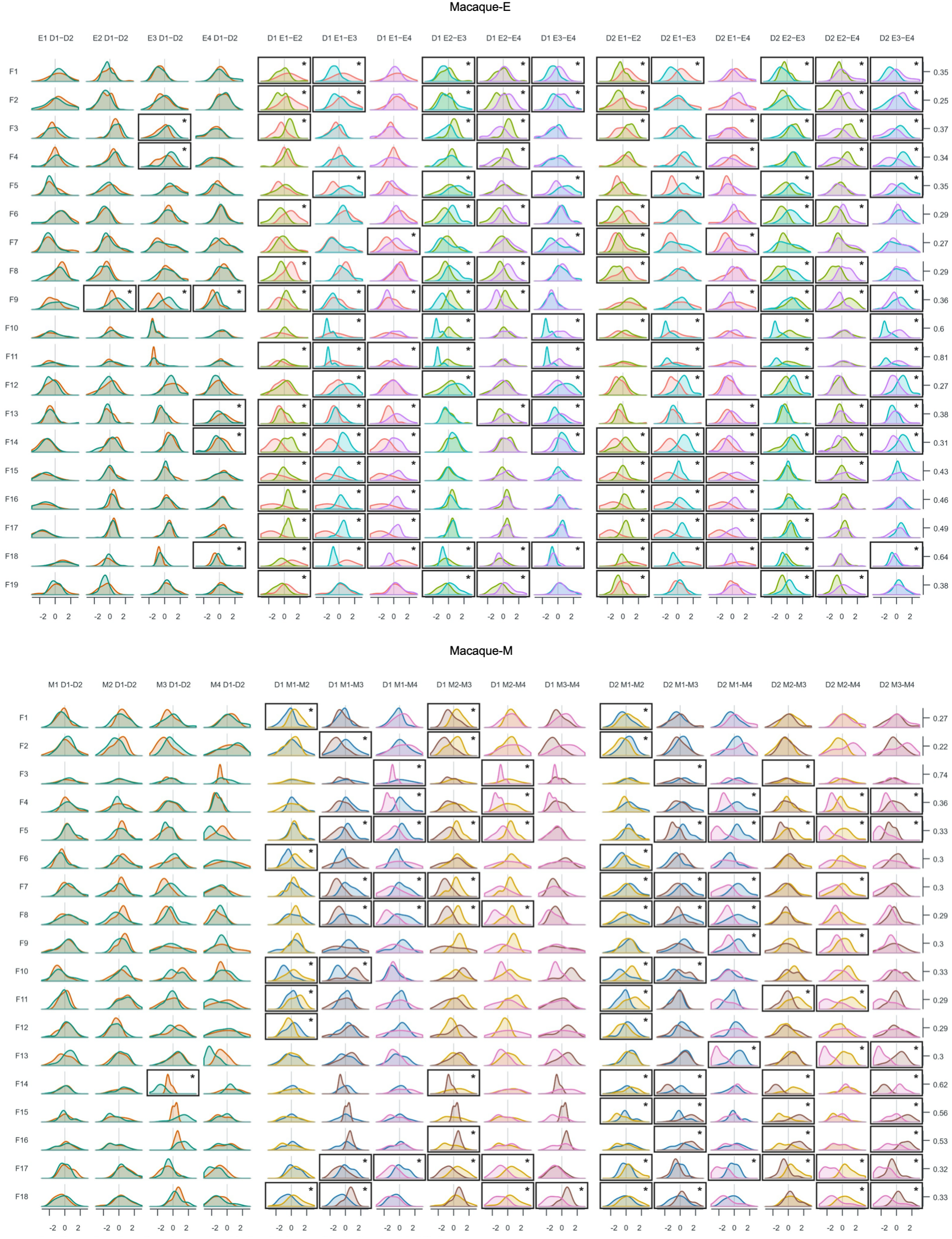
Feature Distributions Across Transcriptomic and Electrophysiological or Morphological Class Contrasts in Macaque MSNs. Related to Figure 7. The upper matrix shows 19 electrophysiological features in 346 frozen E-class consensus cells (D1, n = 163; D2, n = 183) from 52 donors. The lower matrix shows 18 morphological features in 109 frozen M-class consensus cells (D1, n = 47; D2, n = 62) from 40 donors. Hybrid cells were excluded. Each matrix contains 16 contrasts: D1 versus D2 within each class, followed by six pairwise class comparisons within D1 and six within D2. Each tile shows overlaid Gaussian kernel-density estimates for the two groups. Orange and teal indicate D1 and D2 in the first four columns. Remaining curves are colored by E class (E1–E4: coral, green, cyan, and violet) or M class (M1–M4: blue, ochre, brown, and pink). The x-axis shows feature Z scores (−2, 0, and 2); density is expressed per unit Z score. All comparisons within each feature share a common density scale, with half the row-specific maximum indicated at right. Black borders and asterisks identify comparisons meeting both criteria: BH-adjusted q < 0.05 and a donor-bootstrap 95% confidence interval for Hedges’ g excluding zero. This criterion was met by 145/304 electrophysiological and 86/288 morphological feature–contrast combinations. Multiple-testing correction was performed separately within the three prespecified comparison families. Electrophysiological *P* values were obtained using two-sided cell-level Mann–Whitney U tests, with 1,000 donor-level bootstrap resamples for effect-size confidence intervals. Morphological *P* values were obtained using two-sided regression with donor-cluster-robust standard errors, with 5,000 intact-donor bootstrap resamples for confidence intervals. Density curves describe feature distributions, not discrete cell subpopulations. Electrophysiological features were standardized across the 346-cell cohort; morphological features retain frozen Z scores from the complete 126-cell reconstruction cohort. Feature numbering is modality specific, and feature definitions are provided in Figure 7.

## Notes

### Competing Interest Statement

The authors have declared no competing interest.

